# Widespread clonal lineages in the pine bark beetle *Ips acuminatus* revealed by a conspecific genome

**DOI:** 10.64898/2026.12.17.774887

**Authors:** Rama Sarvani Krovi, Aleksander Dziuk, Nermeen R. Amer, Alicja Wierzbicka, Radosław Plewa, Marcin Kadej, Tomasz Jaworski, Adrian Smolis, Maria Oczkowicz, Łukasz Kajtoch

**Affiliations:** Institute of Systematics and Evolution of Animals, Polish Academy of Sciences, Kraków, Poland; Entomology Department, Faculty of Science, Cairo University, Giza, Egypt; Department of Animal Molecular Biology, National Research Institute of Animal Production, Kraków, Poland; Forest Research Institute, Department of Forest Protection, Sękocin Stary, Raszyn, Poland; Department of Invertebrate Biology, Evolution and Conservation, University of Wrocław, Wrocław, Poland

**Keywords:** bark beetle, clonal lineage, genome assembly, pseudogamy, triploidy

## Abstract

In some insects, asexual females persist alongside sexual relatives by using their sperm to trigger egg development, a system called sperm-dependent parthenogenesis or pseudogamy. How such clones are distributed in nature is rarely known. The pine bark beetle *Ips acuminatus* has diploid sexual and triploid pseudogamous females, known from chromosome counts and sex ratios but never studied with genome-wide markers. We assembled a long-read draft genome of *I. acuminatus* (236.6 Mb; 96.7% of conserved single-copy genes complete; 20,098 predicted genes) and used it as the reference for double-digest restriction-site-associated DNA sequencing of 200 beetles from ten forests in Poland. Compared with the genome of the congeneric *I. typographus*, the species’ own reference raised the median proportion of mapped reads from 64% to 97%. Among 176 genotyped beetles (33,682 single-nucleotide polymorphisms), 95 (54%) belonged to five clonal lineages of near-identical genotypes, recovered consistently across relatedness thresholds, marker subsets and an independently assembled dataset. Clone members showed allele read ratios shifted towards the triploid expectation (median minor-allele fraction 0.346 versus 0.423 in sexual beetles). The largest lineage occurred in nine forests up to about 600 km apart, and clone frequency ranged from 0% to 91% among forests. Ancestry clustering identified six genetic groups, five of them clonal lineages, whereas sexual beetles formed a single, weakly differentiated gene pool. Unrecognised clones therefore create false population structure. A few widespread clonal lineages dominate many *I. acuminatus* populations, with consequences for population-genetic studies of partially asexual insects and for understanding outbreaks of this forest pest.

## 1. Introduction

Asexual lineages that depend on sperm from a related sexual form present a classic evolutionary puzzle. In sperm-dependent parthenogenesis (pseudogamy or gynogenesis), clonal females need mating to trigger embryogenesis but do not use the sperm genome, so they compete with the sexual females on whose males they rely (Beukeboom & Vrijenhoek, 1998). Theory predicts that such systems can be ecologically stable only within limits of clonal frequency, and that their persistence depends on niche differences, male mate choice and population density (Kirkendall & Stenseth, 1990). Asexual and sexual forms frequently differ in geographic distribution, a pattern termed geographic parthenogenesis, which has been linked to colonisation of disturbed or marginal habitats, climate, hybridisation and polyploidy (Kearney, 2005; Lundmark & Saura, 2006; Tilquin & Kokko, 2016). Parthenogenetic polyploid lineages are common in weevils (Curculionidae, the family that includes bark beetles), for example in *Eusomus, Otiorhynchus*, *Polydrusus* and *Strophosoma* (Stenberg et al., 2003; Lundmark & Saura, 2006; Kajtoch et al., 2012; Mazur et al., 2016; Kotásková et al., 2018), but these clones reproduce without males. In bark beetles of the genus *Ips*, by contrast, clonal females still require mating: sperm triggers egg development but does not contribute to the offspring genome (Kirkendall, 1990). Testing these ideas requires knowing how many clonal lineages exist, how widely each is distributed, and how they are mixed with sexual individuals in natural populations.

The pine bark beetle *Ips acuminatus* (Gyllenhal, 1827) offers an unusual opportunity to address these questions in an economically important forest pest. It colonises Scots pine (*Pinus sylvestris* L.) and other pines across Eurasia, and although usually considered a secondary pest, it can kill healthy trees when host stress and warm weather allow populations to build up (Raffa et al., 2008; Colombari et al., 2013; Siitonen, 2014; Papek et al., 2024). Its development and that of its nutritional fungal associates are temperature dependent, linking population growth to climate (Papek et al., 2026). The species is also one of few bark beetles with pseudogamous females (Kirkendall et al., 2015), a reproductive mode also reported in the North American *I. tridens* (Hopping, 1964) and *I. borealis*, *I. pilifrons* and *I. perturbatus* (Lanier & Kirkendall, 1986). In *I. acuminatus*, female-biased broods were first described in Norway (Bakke, 1968), pseudogamous females were shown to be triploid (3n = 48) whereas sexual females are diploid (2n = 32) (Lanier & Kirkendall, 1986), and asexual females were found to require mating with males of the sexual form (Kirkendall, 1990; Kirkendall & Stenseth, 1990). Males were reported to discriminate against clonal females (Løyning & Kirkendall, 1996). In Norway, broods were most strongly female-biased in some south-eastern areas (Bakke, 1968), pseudogamy appears to be more frequent where the species occurs at low abundance (Papek et al., 2024), asexual reproduction appears advantageous under harsh temperature conditions (Løyning, 2000), and the proportion of sexual females is associated with winter temperature rather than with parasite pressure (Meirmans et al., 2006). *Wolbachia*, an intracellular bacterium that manipulates reproduction in many arthropods, can induce parthenogenesis (Stouthamer et al., 1999; Werren et al., 2008), but studies have not detected it or other reproductive manipulators as a cause of pseudogamy in *I. acuminatus* (Schebeck et al., 2020).

Despite this body of knowledge, all evidence for clonality in *I. acuminatus* comes from chromosome counts (Lanier & Kirkendall, 1986), sex ratios (Bakke, 1968; Meirmans et al., 2006) and breeding and mating experiments (Kirkendall, 1990; Løyning & Kirkendall, 1996); the only genetic survey examined mitochondrial cytochrome c oxidase subunit I (COI) variation (Panteleev et al., 2020), which cannot distinguish clonal from sexual females. No study has identified clonal lineages genetically, estimated how many there are, or mapped their distribution across populations, and the most recent review lists the dynamics of sexual and asexual forms as an open question (Papek et al., 2024). Genome-wide markers can do this directly: clonemates share near-identical multilocus genotypes (Arnaud-Haond et al., 2007; Kamvar et al., 2014), and polyploid individuals can be recognised from allelic read ratios at heterozygous sites (Gompert & Mock, 2017; Weiß et al., 2018). Such inferences are sensitive to bioinformatic choices, however. Reduced-representation data are affected by reference choice, locus filtering and paralogous loci (Andrews et al., 2016; Shafer et al., 2017; McKinney et al., 2017), and a population of mixed clonal and sexual individuals violates the random-mating assumptions of most population-genetic estimators.

Genomic resources for bark beetles have grown rapidly, from the mountain pine beetle *Dendroctonus ponderosae* Hopk. (Keeling et al., 2013) to highly contiguous and chromosome-level assemblies of the spruce bark beetle *I. typographus*, which revealed extensive inversion polymorphism (Powell et al., 2021; Mykhailenko et al., 2024; Nadachowska-Brzyska et al., 2026). No genome was available for *I. acuminatus*, and a recent multi-species double-digest restriction-site-associated DNA sequencing (ddRAD) study of Polish saproxylic beetles analysed it with de novo loci (Amer et al., 2026). Here we assembled and annotated a long-read genome of *I. acuminatus*, used it as the reference for ddRAD data from 200 beetles from ten forests in Poland (Table 1; Figure 1), and asked: (i) how much a conspecific reference improves read mapping and genotyping compared with the chromosome-level *I. typographus* genome; (ii) whether clonal lineages can be detected genetically, how many lineages there are, and whether they carry a triploid signature; (iii) how clones are distributed among forests; and (iv) how population structure, diversity and differentiation change once clonal and sexual beetles are separated.

**Figure 1.**
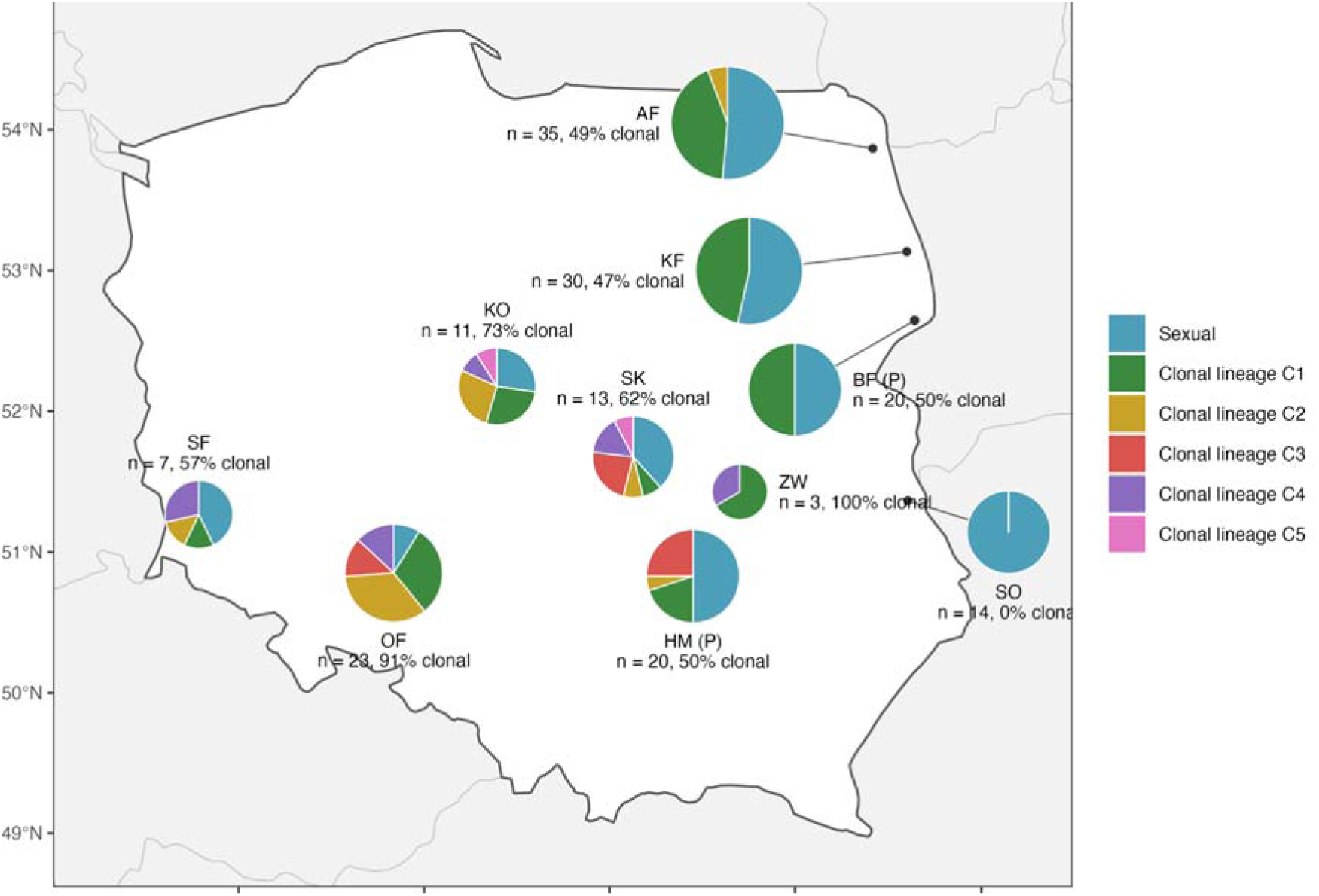
Sampling sites and clonal composition of *Ips acuminatus* in ten Polish forests. Pie charts show the proportions of sexual beetles and of clonal lineages C1–C5 among the 176 retained beetles at each forest, with the number of retained beetles (n) and the percentage of clonal beetles; (P), primeval forest; all other forests are managed. AF, Augustów Forest; BF, Białowieża Forest; HM, Holy Cross Mountains; KF, Knyszyn Forest; KO, Koło Forest District; OF, Oder Forest; SF, Silesian Forest; SK, Skierniewice Forest District; SO, Sobibór Forest District; ZW, Zwoleń Forest District.

**Table 1.** Sampling sites, read mapping to the heterospecific *Ips typographus* (Ityp) and conspecific *I. acuminatus* (IA6) references, retention and clonal composition. T, forest type (P, primeval; M, managed). Map, reads mapped; PP, reads properly paired (site medians, %, over all 200 libraries). Kept: beetles retained after missingness filtering; clonal composition refers to these.

| **Site** | **Forest (mean coordinates)** | **T** | **n** | **Map Ityp** | **Map IA6** | **PP Ityp** | **PP IA6** | **Kept** | **Clon.** | **% clon.** |
|---|---|---|---|---|---|---|---|---|---|---|
| AF | Augustów Forest (53.92 N, 23.30 E) | M | 35 | 66.97 | 97.84 | 43.95 | 92.47 | 35 | 17 | 48.6 |
| BF | Białowieża Forest (52.68 N, 23.67 E) | P | 20 | 64.86 | 97.20 | 44.13 | 91.10 | 20 | 10 | 50.0 |
| HM | Holy Cross Mountains (50.93 N, 20.99 E) | P | 20 | 64.79 | 97.46 | 43.52 | 91.55 | 20 | 10 | 50.0 |
| KF | Knyszyn Forest (53.17 N, 23.63 E) | M | 30 | 64.55 | 97.55 | 43.87 | 91.45 | 30 | 14 | 46.7 |
| KO | Koło Forest District (52.30 N, 18.77 E) | M | 15 | 55.10 | 79.96 | 36.58 | 75.38 | 11 | 8 | 72.7 |
| OF | Oder Forest (50.96 N, 17.61 E) | M | 25 | 64.40 | 93.47 | 42.84 | 88.46 | 23 | 21 | 91.3 |
| SF | Silesian Forest (51.33 N, 15.38 E) | M | 10 | 60.44 | 88.22 | 39.73 | 83.30 | 7 | 4 | 57.1 |
| SK | Skierniewice Forest District (51.79 N, 20.34 E) | M | 15 | 62.50 | 96.62 | 38.22 | 91.02 | 13 | 8 | 61.5 |
| SO | Sobibór Forest District (51.40 N, 23.46 E) | M | 15 | 62.78 | 98.51 | 38.10 | 91.02 | 14 | 0 | 0.0 |
| ZW | Zwoleń Forest District (51.52 N, 21.55 E) | M | 15 | 7.25 | 14.93 | 4.53 | 13.65 | 3 | 3 | 100 |
| All |  |  | 200 | 64.09 | 96.57 | 42.75 | 90.82 | 176 | 95 | 54.0 |

Every library mapped better to IA6 (paired Wilcoxon V = 20,100, n = 200, *P* < 2.2 × 10<sup>−16</sup>).

## 2. Results

### 2.1 A draft genome of Ips acuminatus

The final Flye assembly of isolate IA6 (hereafter IA6), after purging and contamination screening, spans 236.6 Mb in 12,645 contigs (contig N50 55.4 kb; longest contig 2.88 Mb) and recovers 96.7% complete coleoptera_odb12 Benchmarking Universal Single-Copy Orthologs (BUSCOs) (91.4% single-copy, 5.3% duplicated; Table 2). The hifiasm assembly of the same reads was smaller and markedly less complete (179.8 Mb; 70.1% complete BUSCOs; Figures S1–S4). Of the purged assembly used as the ddRAD reference, 92.9% aligned to *I. typographus* and 91.8% (222.0 Mb in 7,413 contigs) was assigned to its 16 linkage groups, with 13 linkage groups receiving 0.75–1.27 times their own length (Table S1). Each aligned position was covered by a median of 1.17 IA6 alignments, indicating little redundant sequence. The assembly is 23% larger than the k-mer estimate of 192 Mb obtained from a different individual; k-mer methods often underestimate the size of repeat-rich genomes, and the low proportion of duplicated BUSCOs (5.3%) and the low alignment stacking suggest that residual haplotypic duplication is limited, although it cannot be excluded for a sample of unknown ploidy. Interspersed repeats occupy 107.5 Mb (45.4%) of the final assembly, with a large unclassified fraction (20.6%) and an excess of young copies at low Kimura divergence (Figure 2; Figures S5, S6). The annotation contains 20,098 genes (22,500 transcripts; 94.6% complete protein BUSCOs), of which 83.0% received an eggNOG assignment.

**Figure 2.**
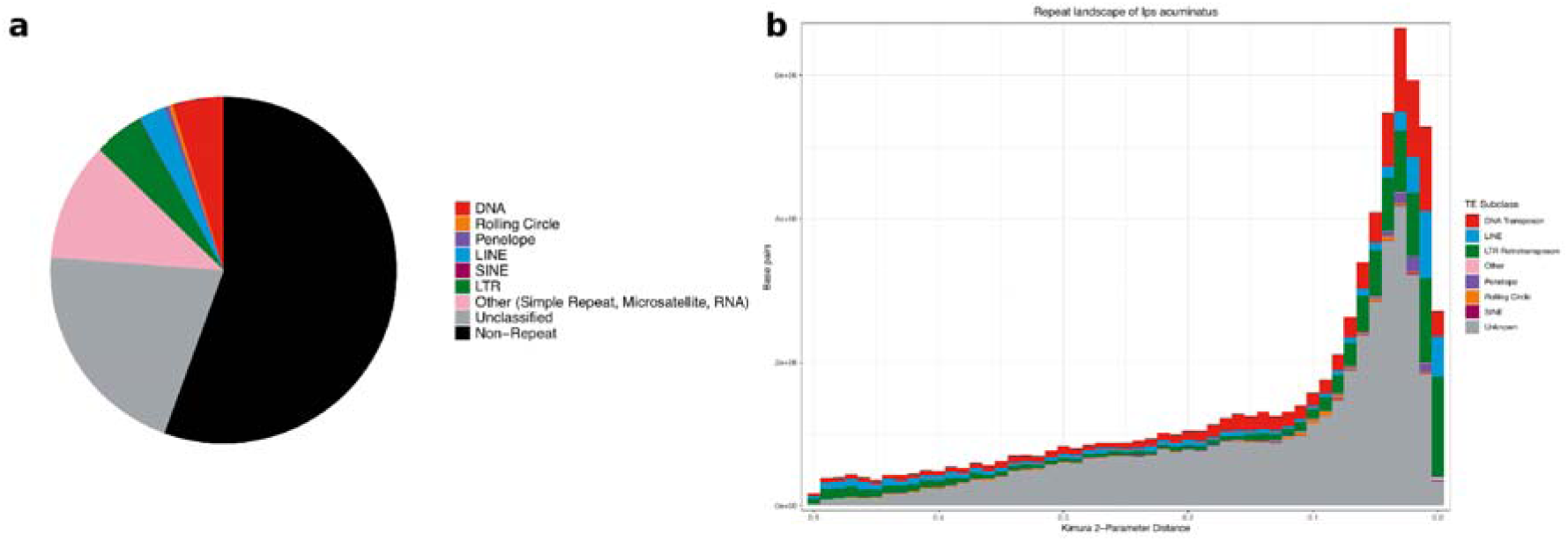
Repeat content of the *Ips acuminatus* IA6 assembly (Earl Grey annotation). (a) Proportion of the 236.6-Mb assembly in each repeat class (DNA transposons, LINE, SINE, LTR retrotransposons, Penelope-like elements, rolling-circle elements, other and unclassified repeats) and in non-repetitive sequence; interspersed repeats occupy 107.5 Mb (45.4%). (b) Repeat landscape: base pairs of each repeat class by Kimura two-parameter divergence from the family consensus; low divergence indicates recent insertions.

**Table 2.** Assembly and annotation statistics for *Ips acuminatus* isolate IA6.

| **Metric** | **hifiasm (primary contigs)** | Flye + purge_dups (final assembly) |
|---|---|---|
| Assembly span | 179.8 Mb | 236.6 Mb |
| Contigs | 8,401 | 12,645 |
| Contig N50 | 31.4 kb | 55.4 kb |
| Longest contig | 798 kb | 2.88 Mb |
| BUSCO complete (single / duplicated) | 70.1% | 96.7% (91.4 / 5.3) |
| BUSCO fragmented / missing | – | 1.9% / 1.3% |
| Assigned to *I. typographus* linkage groups | – | 222.0 Mb, 7,413 contigs* |
| Interspersed repeats | – | 107.5 Mb (45.4%) |
| Protein-coding genes / transcripts | – | 20,098 / 22,500 |
| Protein BUSCO complete (single / duplicated) | – | 94.6% (80.9 / 13.7) |
| Genes with eggNOG / Pfam / GO / KEGG | – | 83.0% / 76.0% / 54.6% / 50.0% |

BUSCO: coleoptera\_odb12, n = 3,729. Genome-size estimate (GenomeScope2, k = 21, different individual): 192 Mb.
\*Computed on the purged assembly before contamination screening (241.9 Mb), which was used as the ddRAD reference.

### 2.2 A conspecific reference improves ddRAD mapping in every library

Every one of the 200 libraries mapped better to the IA6 assembly than to *I. typographus* (paired Wilcoxon V = 20,100, *P* < 2.2 × 10^−16^; Figure 3). The median proportion of mapped reads rose from 64.1% to 96.6% (median gain 30.8 percentage points) and that of properly paired reads from 42.8% to 90.8% (+46.9 points). Outside ZW (site codes in Table 1), site medians rose from 55.1–67.0% to 80.0–98.5% mapped (Table 1). ZW libraries mapped poorly to both references (site medians 7.3% and 14.9%). Twelve of the 15 ZW libraries mapped at only 2–33% to the conspecific reference despite DNA concentrations of 6–158 ng µL^−1^ and normal read quality, indicating that most of their reads did not derive from *I. acuminatus*; the three retained ZW libraries mapped at 73–81%. Of 750 unmapped ZW reads, 271 (36%) had a Basic Local Alignment Search Tool (BLAST) hit, and 253 of these (93%) were bacterial, found in 14 of the 15 libraries, mainly *Pseudomonas*, *Acinetobacter*, *Sphingobacterium*, *Chryseobacterium* and *Serratia*. Only six (2%) matched *Ips*. In the two control libraries, hits were almost exclusively to *Ips* and none were bacterial. In the heterospecific pipeline, Picard flagged 97.8% of read pairs as duplicates in a representative library, so that variant calling used about 2% of the data; this set yielded 4,902 variants, and 14 individuals (9 ZW, 2 SF, 2 SK, 1 KO) were excluded for missingness.

**Figure 3.**
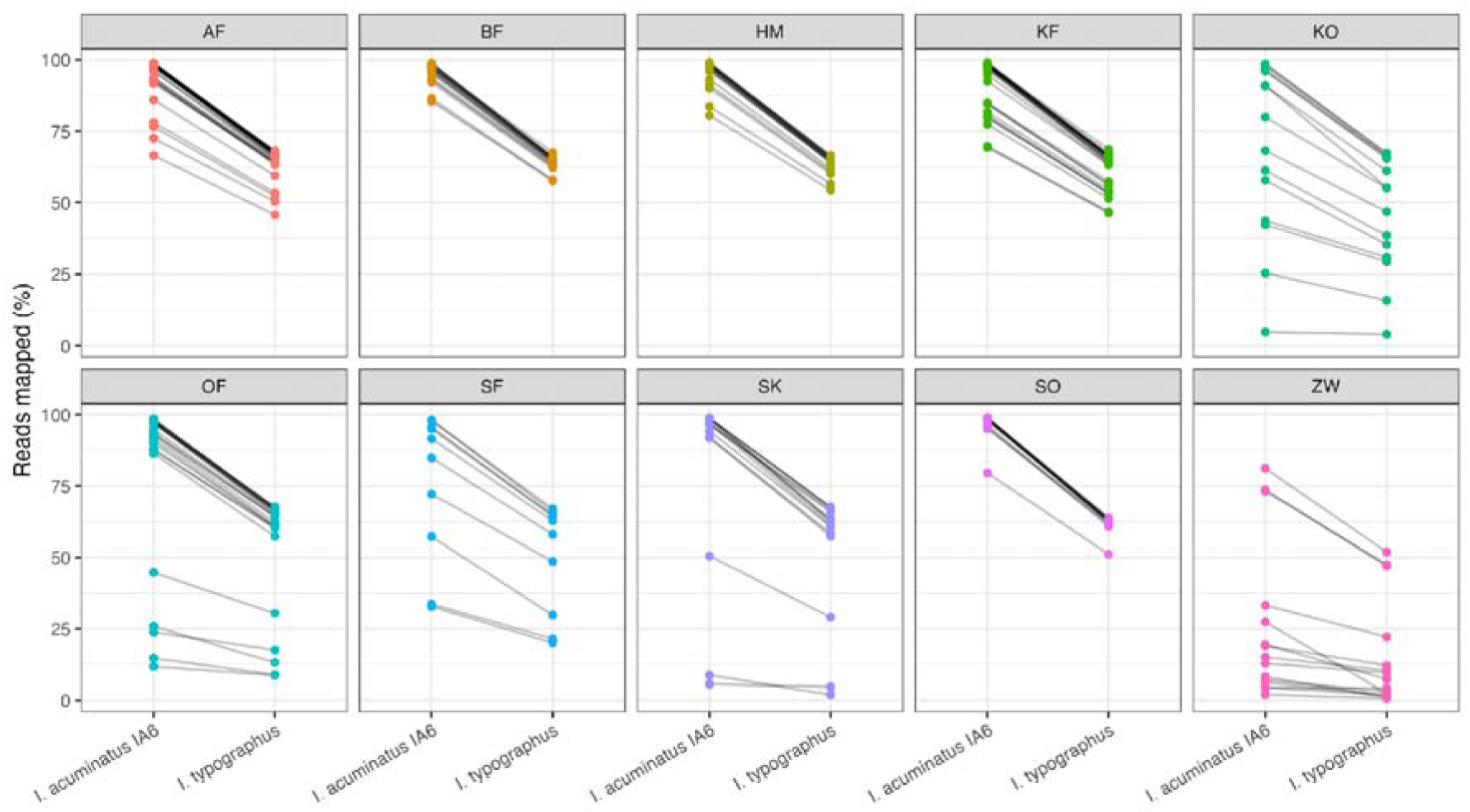
Percentage of ddRAD reads of each of the 200 *Ips acuminatus* libraries mapped to the heterospecific *Ips typographus* reference and to the conspecific *I. acuminatus* IA6 reference, by forest. Lines join the two values for each library. AF, Augustów Forest; BF, Białowieża Forest; HM, Holy Cross Mountains; KF, Knyszyn Forest; KO, Koło Forest District; OF, Oder Forest; SF, Silesian Forest; SK, Skierniewice Forest District; SO, Sobibór Forest District; ZW, Zwoleń Forest District.

### 2.3 Genotype dataset

Joint genotyping produced 1,285,424 raw variants, of which 568,586 biallelic single-nucleotide polymorphisms (SNPs) passed hard filters. Twenty-four beetles exceeded 50% missingness (12 of 15 ZW; Fisher’s exact test, *P* = 1.7 × 10^−10^; 4 KO, 3 SF, 2 SK, 2 OF and 1 SO), leaving 176. After site filtering and removal of 3,870 sites with excess heterozygosity, the main set contained 33,682 SNPs and the unlinked set 4,278 SNPs (Table S2).

### 2.4 Five clonal lineages make up more than half of the beetles

Kinship estimates were strongly bimodal: 1,808 pairs of beetles had kinship above 0.354, whereas the median across all pairs was −0.17. These pairs resolved into five lineages of near-identical genotypes containing 95 of 176 beetles (54.0%; Table 3; Table S3). The lineages comprised 57 (C1), 16 (C2), 11 (C3), 9 (C4) and 2 (C5) beetles. Median identity-by-state (IBS) within lineages was 0.985, compared with 0.827 between sexual beetles from the same site, and 1,483 of the 1,808 clonemate pairs involved beetles from different forests. In the principal component analysis (PCA), each lineage formed a tight cluster separate from a single cloud of sexual beetles (Figure 4a). PC1 (8.6%) separated lineage C1, whose members had the lowest missingness of all groups; this explains the association of PC1 with per-individual missingness (R² = 0.175) and with site (R² = 0.175; Table S4; Figure S7).

**Figure 4.**
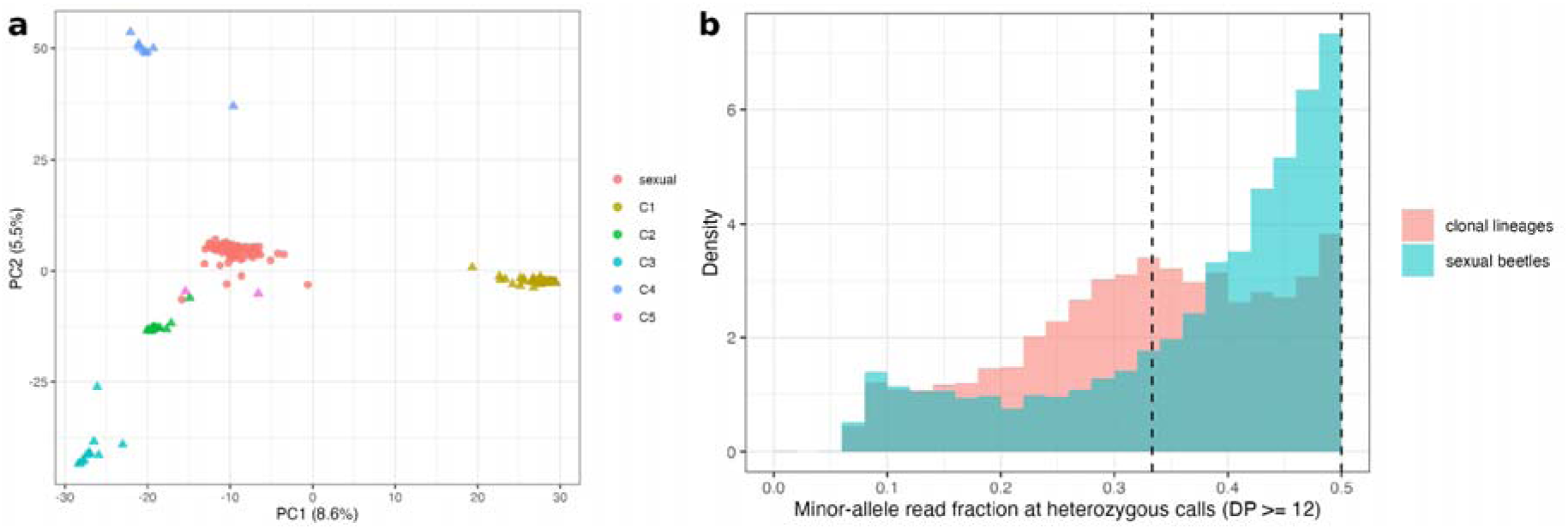
Clonal lineages in *Ips acuminatus*. (a) PCA of 176 beetles (4,278 unlinked SNPs) coloured by clonal lineage (C1–C5) or sexual; triangles, clonal beetles; circles, sexual beetles. (b) Minor-allele read fraction at heterozygous calls (depth ≥ 12) in clonal and sexual beetles; dashed lines mark 1/3 (triploid AAB expectation) and 0.5 (diploid).

**Table 3.** Clonal lineages of *Ips acuminatus*. Lineages are connected components of beetle pairs with KING-robust kinship > 0.354; members of each lineage are listed in Table S3. Forest codes: AF, Augustów Forest; BF, Białowieża Forest; HM, Holy Cross Mountains; KF, Knyszyn Forest; KO, Koło Forest District; OF, Oder Forest; SF, Silesian Forest; SK, Skierniewice Forest District; SO, Sobibór Forest District; ZW, Zwoleń Forest District.

| **Lineage** | **Beetles** | **Forests** | **Distribution (beetles per forest)** |
|---|---|---|---|
| C1 | 57 | 9 | AF 15, BF 10, KF 14, OF 7, HM 4, KO 3, ZW 2, SF 1, SK 1 |
| C2 | 16 | 6 | OF 8, KO 3, AF 2, HM 1, SF 1, SK 1 |
| C3 | 11 | 3 | HM 5, OF 3, SK 3 |
| C4 | 9 | 5 | OF 3, SF 2, SK 2, KO 1, ZW 1 |
| C5 | 2 | 2 | KO 1, SK 1 |
| Sexual | 81 | 9 | AF 18, KF 16, SO 14, BF 10, HM 10, SK 5, KO 3, SF 3, OF 2 |

Median identity-by-state within lineages 0.985; between sexual beetles from the same forest 0.827. Median minor-allele read fraction at heterozygous calls: clonal 0.346 (n = 95), sexual 0.423 (n = 81); Wilcoxon *P* = 6.4 × 10<sup>−22</sup>.

Lineage assignments were unchanged with all SNPs, with depth-filtered genotypes and with strictly called sites (adjusted Rand index, ARI = 1), stable under SNP resampling (median ARI = 1; minimum 0.978 with 25% of SNPs) and for kinship thresholds of 0.354–0.40 and IBS thresholds of 0.93–0.95 (ARI ≥ 0.99; Table S5). Members of each lineage shared 8.2–12.8% of sites as fixed heterozygotes, compared with at most 0.3% in sets of sexual beetles, as expected under clonal inheritance, which preserves heterozygosity, rather than under inbreeding, which erodes it (Warren et al., 2018). Genotype mismatches within lineages decreased from 5.3% at 5–9× to 1.9% at ≥ 30× depth, consistent with genotyping error. Clone members had lower missingness than sexual beetles (median 2.8% versus 8.9%), but this did not drive lineage detection, which was identical on sites called in ≥ 95% of beetles. Two sexual beetles (IaKOb1, IaOFe4) had skewed allele ratios (median minor-allele fraction 0.22 and 0.28) and intermediate relatedness to several lineages (kinship 0.19–0.30), consistent with mixed DNA samples; they linked lineages C1 and C2 at thresholds below 0.33 but did not affect assignment at 0.354. All pairs within each lineage exceeded the threshold (minimum kinship 0.356–0.419), the highest kinship between members of different lineages was 0.205, and excluding the two putative mixed samples left the lineages unchanged at 0.354 and kept C1 and C2 separate even at 0.30. Relaxing or omitting the excess-heterozygosity filter (4,651 and 4,704 SNPs) recovered the same five lineages (ARI = 0.982; one additional beetle assigned to a lineage; Table S5).

### 2.5 Clone members carry a triploid allelic signature

At heterozygous calls, the minor-allele read fraction of sexual beetles was concentrated near 0.5, as expected for diploids, whereas clone members showed a broad mode near 1/3 (Figure 4b). The median of per-individual medians was 0.346 in clonal beetles (n = 95) and 0.423 in sexual beetles (n = 81; Wilcoxon *P* = 6.4 × 10^−22^). Together with near-identical genotypes, this pattern is consistent with clonal triploid females as described by karyology (Lanier & Kirkendall, 1986). Independently of lineage assignment, a read-count likelihood model classified all 95 clonal beetles as triploid-like and 73 of 81 sexual beetles as diploid-like (Fisher’s exact test, *P* = 7 × 10^−41^; Table S5); the eight exceptions included the two putative mixed samples. nQuire supported the same separation: the likelihood advantage of the diploid over the triploid model was about sevenfold smaller in clonal than in sexual beetles (median Δ log-likelihood 2,885 versus 20,752; Wilcoxon *P* < 10^−13^), and non-diploid models were favoured for 30 of 95 clonal but 2 of 80 sexual beetles (one sexual beetle could not be classified), although best-fitting models for individual beetles were mostly diploid, as expected for reduced-representation data with polymerase chain reaction (PCR) duplicates.

### 2.6 Clonal lineages are widespread but unevenly distributed

Lineage C1 occurred in nine of the ten forests, from Augustów Forest in the north-east to Silesian Forest in the south-west, about 600 km apart; C2 occurred in six forests, C4 in five, C3 in three and C5 in two (Table 3; Figure 1). The proportion of clonal beetles differed among forests (binomial generalized linear mixed model, GLMM; likelihood-ratio χ^2^ = 33.6, df = 8, *P* < 0.001; trap-level permutation *P* = 0.001; without SO χ^2^ = 16.1, df = 7, *P* = 0.024; trap variance ≈ 0), from 0% at SO and 47–50% at AF, BF, HM and KF to 57–73% at SF, SK and KO and 91% at OF; all three retained ZW beetles were clonal (Table 1). Clone frequency was similar in primeval (BF, HM: 20 of 40, 50%) and managed forests (75 of 136, 55%). The north-eastern forests contained mainly C1, whereas the central and south-western forests harboured up to five lineages. Clone frequency was higher in the two western trapped forests (OF and SF; 25 of 30 beetles, 83%) than in the four trapped forests of north-eastern Poland and the Holy Cross Mountains (51 of 105, 49%; χ2 = 11.5, df = 1, P < 0.001).

### 2.7 Clones generate apparent population structure; sexual beetles form one gene pool

With all 176 beetles, sparse non-negative matrix factorisation (sNMF) cross-entropy decreased steeply to a minimum at K = 6 (0.202 versus 0.332 at K = 1; Figure 5). One ancestry component was shared by all sexual beetles at every site, and each of the other five corresponded to a clonal lineage. Discriminant analysis of principal components (DAPC) with sites as prior groups assigned 34.3% of beetles correctly (chance 11.1%; Figure S8), and pairwise fixation index FST ranged from −0.019 to 0.092, the highest value involving SO (BF–SO). When clones were removed, sNMF cross-entropy was lowest at K = 1 and increased with K (0.396 at K = 1 versus 0.400 at K = 2; Figure 5b), indicating a single sexual gene pool. Pairwise FST among sexual beetles was low (0.011–0.031; all bootstrap intervals above zero; Table S6) but global differentiation was significant (*F*_ST_ = 0.021, permutation *P* = 0.003), and DAPC assigned 54% of sexual beetles to their site (chance 17%). Rarefied expected heterozygosity was similar among sites (0.114–0.120; Table 4). The inbreeding coefficient *F*_IS_ in sexual beetles was positive at all sites (0.14–0.21).

**Figure 5.**
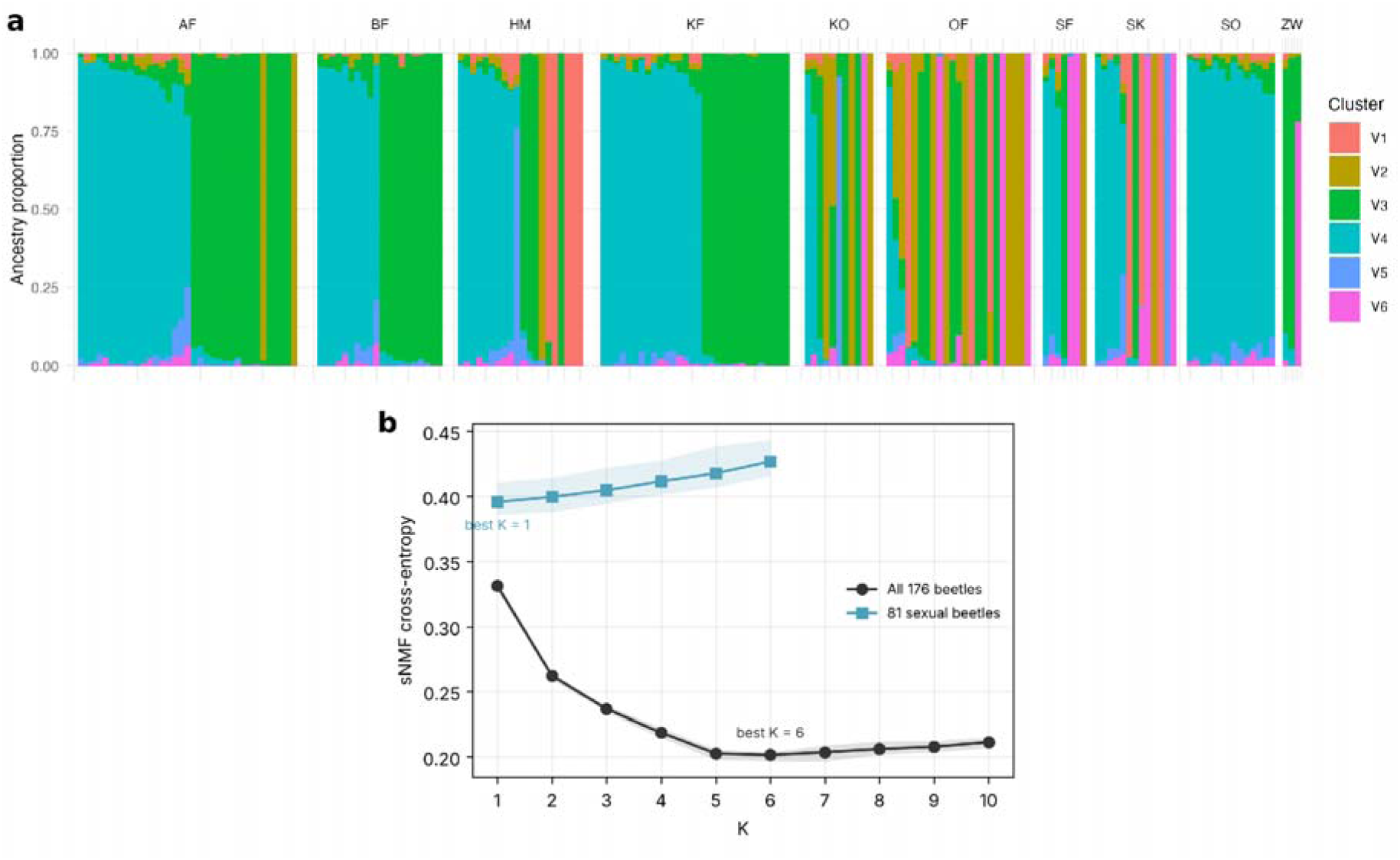
Ancestry analysis of *Ips acuminatus*. (a) sNMF ancestry proportions of 176 *Ips acuminatus* beetles at K = 6, grouped by forest; the cyan component is shared by sexual beetles and the other components correspond to clonal lineages. (b) sNMF cross-entropy for all beetles (K = 1–10) and for sexual beetles only (K = 1–6); lines are means and shading the range over ten replicates. AF, Augustów Forest; BF, Białowieża Forest; HM, Holy Cross Mountains; KF, Knyszyn Forest; KO, Koło Forest District; OF, Oder Forest; SF, Silesian Forest; SK, Skierniewice Forest District; SO, Sobibór Forest District; ZW, Zwoleń Forest District.

**Table 4.** Genetic diversity of sexual *Ips acuminatus* beetles by forest (forests with ≥ 5 sexual beetles), rarefied to n = 5 (mean and 95% interval over 100 subsamples), and mean pairwise *F*_ST_ to the other forests. H_O_, observed and H_E_, expected heterozygosity; *F*_IS_, inbreeding coefficient. AF, Augustów Forest; BF, Białowieża Forest; HM, Holy Cross Mountains; KF, Knyszyn Forest; SK, Skierniewice Forest District; SO, Sobibór Forest District.

| **Site** | **Sexual n** | **H<sub>O</sub>** | **H<sub>E</sub>** | **F<sub>IS</sub>** | **Mean F<sub>ST</sub>** |
|---|---|---|---|---|---|
| AF | 18 | 0.099 (0.086–0.115) | 0.119 (0.113–0.124) | 0.17 (0.07–0.25) | 0.016 |
| BF | 10 | 0.101 (0.090–0.110) | 0.117 (0.113–0.120) | 0.14 (0.08–0.21) | 0.018 |
| HM | 10 | 0.097 (0.087–0.107) | 0.118 (0.113–0.122) | 0.17 (0.11–0.23) | 0.023 |
| KF | 16 | 0.093 (0.088–0.098) | 0.116 (0.115–0.118) | 0.20 (0.15–0.24) | 0.017 |
| SK | 5 | 0.096 | 0.120 | 0.20 | 0.027 |
| SO | 14 | 0.091 (0.084–0.099) | 0.114 (0.113–0.116) | 0.21 (0.15–0.26) | 0.022 |

SK has exactly five sexual beetles, so no rarefaction interval is given. Pairwise values are in Table S6.

### 2.8 Populations without clones and with low mapping

SO was the only population without detected clones (0 of 14; 95% exact binomial confidence interval for clone frequency 0–23%); with 14 retained beetles, observing no clones would be very unlikely (binomial *P* ≤ 2 × 10^−4^) if clone frequency were at least as high as at the trapped sites (47–91%). In the dataset including clones it appeared to be the most differentiated population (mean *F*_ST_ to other sites 0.066 versus 0.032 among other sites) and to have reduced heterozygosity (permutation *P* = 0.008). Among sexual beetles only, however, SO did not differ from other sites in heterozygosity (difference −0.008, *P* = 0.24) or expected heterozygosity (0.114 versus 0.116–0.120), and its mean *F*_ST_ to other sites (0.022) was close to that among the remaining sites (0.020). ZW lost 12 of 15 libraries to missingness; all three retained ZW beetles belonged to clonal lineages (two C1, one C4). In the lenient all-sample set, the seven ZW beetles with sufficient heterozygous calls had a median minor-allele fraction of 0.333, and nine ZW pairs shared more than 95% of genotypes.

### 2.9 Comparison with the de novo Stacks dataset

The de novo Stacks dataset (180 beetles, 1,157 SNPs) showed three tight PCA clusters each containing beetles from most sites, an ADMIXTURE optimum at K = 5 with near-binary memberships interleaved within sites, and weak DAPC discrimination (about 20% correct assignment against 11% expected by chance) (Figures S9–S13). Because ADMIXTURE assumes random mating, groups of near-identical clonal genotypes form discrete clusters rather than geographic populations. For the 173 beetles present in both datasets, ADMIXTURE clusters corresponded to the reference-based lineages (χ² = 669.1, simulated *P* < 0.0001; Table S7): all members of C1 (n = 55), C2 (n = 16), C3 (n = 11) and C4 (n = 8) were assigned to a single lineage-specific cluster each, while 79 of 81 sexual beetles and the two C5 beetles formed the fifth cluster. The two sexual beetles in the C2 cluster were the putative mixed samples (Stacks memberships 0.48 and 0.59). Two pipelines sharing no SNPs therefore recovered the same clonal lineages.

## 3. Discussion

### 3.1 Widespread clonal lineages in a pseudogamous bark beetle

These data provide the first molecular identification of clonal lineages in *Ips acuminatus*. More than half of the trapped beetles belonged to five lineages, and the largest was present in nine forests across Poland. Earlier work established pseudogamy and triploidy from sex ratios, karyology and breeding (Bakke, 1968; Lanier & Kirkendall, 1986; Kirkendall, 1990), and showed that sexual and asexual females coexist with frequencies varying among Norwegian populations (Meirmans et al., 2006). Our results add the genetic identity of the clones: rather than many locally derived clones, a small number of lineages is shared across hundreds of kilometres. This pattern suggests either repeated long-distance dispersal of clonal females, consistent with the strong flight capacity of bark beetles, or an ancient origin followed by range-wide spread. Distinguishing these requires sampling across the species’ range and estimating clone ages from accumulated mutations.

### 3.2 Ploidy and reproductive mode

Allelic read ratios of clone members were shifted towards the triploid expectation, matching the karyological evidence that pseudogamous females are triploid (Lanier & Kirkendall, 1986). Read-ratio methods are informative at moderate depth but do not prove ploidy (Gompert & Mock, 2017; Weiß et al., 2018; Dufresne et al., 2014), and the broad distribution observed here reflects sampling noise at about 20× coverage. The genome comes from a single beetle of unknown sex. If this beetle was a triploid clonal female, the assembly may retain extra haplotype copies and slightly favour mapping of reads from its own lineage.

### 3.3 Unrecognised clones create spurious population structure

Clonal lineages accounted for all clustering signal in the full dataset: sNMF selected six components, five of them clones, while sexual beetles formed a single gene pool. The same lineages produced the tight, site-independent PCA clusters and the K = 5 ADMIXTURE solution in the de novo Stacks data, where four clusters corresponded one-to-one to lineages C1–C4. Without recognising clones, the data would have suggested several genetic groups and a distinct SO population. This illustrates a general risk for reduced-representation studies of species with partial asexuality: kinship and multilocus-genotype screens should precede structure analyses, and statistics assuming random mating should be computed on clone-corrected data (Arnaud-Haond et al., 2007; Kamvar et al., 2014). Clone detection here also depended on bioinformatic choices. Duplicate marking discarded almost all ddRAD reads in the heterospecific pipeline, and collapsed paralogues inflated kinship until sites with excess heterozygosity were removed (McKinney et al., 2017). The conspecific genome increased mapped reads by about one half and properly paired reads by about twofold in every library, consistent with reports that aligning to a related species’ genome reduces mapping success and biases genotyping and differentiation estimates in RADseq data (Shafer et al., 2017; Bohling, 2020).

### 3.4 The sexual gene pool

Sexual beetles from six forests formed one gene pool without discrete clusters and with weak, though significant, differentiation among sites (*F*_ST_ 0.011–0.031; global *F*_ST_ = 0.021), as expected for a mobile bark beetle with a continuous host distribution. Positive *F*_IS_ in sexual beetles (0.14–0.21) may reflect null alleles from restriction-site polymorphism, under-calling of heterozygotes at modest depth, or fine-scale structure within forests; it is unlikely to reflect undetected clones, which would appear as near-identical genotypes. Because clones cannot exchange genes with sexual beetles, the effective size of the sexual population is smaller than trap counts suggest (Frankham, 1995), which matters for genetic monitoring.

### 3.5 Clone frequency, outbreak status and region

SO, sampled in 2017 during a local outbreak, was the only population without detected clones, and among sexual beetles it was neither less diverse nor more differentiated than other sites; its apparent distinctness in the full dataset arose entirely from the absence of clones. Because SO was sampled six years before the other forests, we cannot tell whether it represents a persistently sexual population or a temporary state during the outbreak. Its clone-free composition nevertheless agrees with reports that pseudogamy is more frequent where *I. acuminatus* occurs at low abundance (Bakke, 1968; Papek et al., 2024), and with theory predicting that dense populations favour sexual females (Kirkendall & Stenseth, 1990). Clone frequency was also higher in the western forests than in north-eastern Poland (Section 2.6), consistent with regional variation in the frequency of pseudogamous females reported from Norway (Bakke, 1968; Meirmans et al., 2006), although with only two western forests this cannot be separated from site effects. Clone frequencies at the reared sites (KO and SK) were intermediate but may be affected by the different sampling method. Resampling SO and sampling outbreak and non-outbreak stands across regions in the same year would separate the effects of time, outbreak status and climate.

### 3.6 Implications for monitoring and forest protection

Pheromone traps catch sexual and clonal females alike, so trap counts alone do not reveal reproductive mode. Because clonal females produce only daughters but depend on males of the sexual form, the local proportion of clones influences population growth rates and sex ratios (Kirkendall & Stenseth, 1990), and temperature-dependent development (Papek et al., 2026) may interact with reproductive mode. The genome and ddRAD workflow presented here provide a practical screen for clonal lineages that can be applied to trap samples in outbreak and non-outbreak stands. Linking clone frequency to stand condition, climate and outbreak history is a priority for future work.

### 3.7 Limitations

Ploidy and sex of clone members were inferred, not measured; flow cytometry or chromosome counts of fresh material and sexing of genotyped beetles are needed to confirm triploidy and an all-female composition. Collection method and year differed among sites (pheromone trapping in 2023, rearing from infested pine at KO, SK and ZW, and a 2017 outbreak sample at SO), and reared beetles may include siblings, which would inflate clone frequencies at those sites. Twelve of 15 ZW libraries mapped poorly because they contained mostly bacterial DNA rather than DNA of another species: most identifiable unmapped reads belonged to bacteria typical of decaying insects, including the insect pathogen *Serratia marcescens*, suggesting that these beetles died or began to decay during rearing before preservation. ZW was therefore not interpreted further. Genotypes were called assuming diploidy; ploidy-aware genotype calling was not used, so dosage of triploid genotypes was not resolved. Low sample sizes at KO, OF, SF and ZW after removing clones prevented sexual-only estimates for those sites. The assembly is a contig-level, unpolished draft without transcript evidence for gene models.

## 4. Conclusions

A conspecific genome transformed ddRAD analysis of *I. acuminatus*, improving mapping in every library and revealing that five clonal lineages make up more than half of the beetles across ten Polish forests. One lineage spans about 600 km, clone frequency varies from 0% to 91% among forests, and the sexual beetles form a single weakly structured gene pool. Recognising clones is essential for valid population-genetic inference in this and other partially asexual species, and offers a new tool for understanding the population dynamics of this forest pest. Routine genotyping of trap catches can distinguish clonal from sexual beetles and should be considered when interpreting monitoring data for *I. acuminatus*. For reared material, beetles should be preserved promptly: most unmapped reads in the ZW libraries were bacterial, probably from beetles that died or decayed during rearing before preservation.

## 5. Experimental procedures

### 5.1 Sampling

Adult *I. acuminatus* were obtained from ten forests across Poland (Table 1; Figure 1). In six forests (AF, BF, HM, KF, OF, SF), beetles were caught in 2023 with pheromone-baited traps hung on trees at two to seven sub-sites each, as part of a multi-species study of saproxylic beetles (Amer et al., 2026). In three managed pine stands, beetles were reared from infested pine material: Koło (KO, 2 September 2023), Skierniewice (SK, 2 September 2023) and Zwoleń (ZW, 15 September 2023) forest districts, with three sub-samples per site. Beetles from Sobibór Forest District (SO) were collected on 29 August 2017 during a local outbreak. Five beetles were analysed per sub-site or sub-sample (200 in total). Sites in Białowieża Forest (BF) and the Holy Cross Mountains (HM) are situated in primeval forests (P); all others are situated in managed forests (M). Coordinates in Table 1 are means of sub-site positions for the six trapped forests and the location of the rearing or collection site for KO, SK, SO and ZW; coordinates, collection method and date of every sub-site are given in Table S8.

### 5.2 ddRAD library preparation and sequencing

DNA was extracted from whole adult beetles with the Sherlock AX kit (A&A Biotechnology) and normalised to 20 ng µL^−1^. ddRAD libraries were prepared following Bayona-Vásquez et al. (2019): 5 µL of DNA was digested with EcoRI and NheI for 1 h at 37 °C together with iTru fusion adapters carrying internal tags (iTru_NheI_R1_stub_A–H, iTru_EcoRI_R2_RC_stub_1–12), followed by ligation with T4 DNA ligase. Ligation products were pooled, purified with AMPure XP beads (Beckman Coulter) and amplified with i5 and i7 indexing primers. PCR products were purified, quantified with a Qubit fluorometer and checked on a TapeStation, and fragments of 400–600 bp were selected on a Pippin Prep (Sage Science). Libraries were pooled at 2 nM and sequenced as 150-bp paired-end reads on an Illumina NovaSeq X Plus (10B flow cell; Admera Health, USA) on a single flow cell (160 libraries on lane 4 and 40 on lane 5), targeting about 4 million reads per sample. Reads were demultiplexed, quality-filtered (Phred < 30) and rescued with process_radtags (Stacks v2.68; Catchen et al., 2013; Rochette et al., 2019) using the EcoRI and NheI cut sites. Read quality was summarised with MultiQC (Ewels et al., 2016).

### 5.3 Long-read sequencing and genome assembly

High-molecular-weight DNA was extracted from a single adult (isolate IA6, BioSample SAMN64510170; sex and collection locality not recorded) with the Quick-DNA HMW MagBead Kit (Zymo Research, D6060) and sequenced on PromethION 24, Oxford Nanopore Technologies (ONT) R10.4.1 flow cells (e8.2 chemistry, simplex). Reads were basecalled with Dorado (model dna_r10.4.1_e8.2_400bps_hac@v5.0.0), yielding 16.3 Gb with a read N50 of 3,329 bp (half of all bases were in reads of this length or longer). Genome size was estimated with GenomeScope2 v2.0.1 (k = 21, ploidy 2; Ranallo-Benavidez et al., 2020) from Illumina k-mer counts of a different *I. acuminatus* individual (haploid estimate 192 Mb; ONT coverage ≈ 85× of the estimate and 69× of the final assembly span).

All passing reads were assembled with Flye v2.9.6 (--nano-hq; Kolmogorov et al., 2019). For comparison, the same reads were assembled with hifiasm v0.25.0-r726 in --ont mode (Cheng et al., 2021). Haplotigs and overlapping duplicate contigs were removed with purge_dups v1.2.6 (Guan et al., 2020): reads were mapped with minimap2 v2.31-r1302 (-x map-ont; Li, 2018), per-base depth was computed with pbcstat, cut-offs were derived from the modal depth (PEAK) with calcuts -l 5 -m round(0.7 × PEAK) -u round (2.5 × PEAK), the assembly was self-aligned (minimap2 -x asm5 -DP), and duplicates were removed with purge_dups -2 and get_seqs -e. Contaminant contigs were then removed to give the final assembly deposited in GenBank (236.6 Mb, 12,645 contigs); ddRAD analyses used the purged assembly before this screening (241.9 Mb, 12,770 contigs). No consensus polishing was applied because insufficient DNA from the sequenced individual remained for short-read sequencing. Gene-space completeness was assessed with BUSCO v6.1.0 against coleoptera_odb12 (n = 3,729; Manni et al., 2021), and statistics were computed with SeqKit v2.13.0 (Shen et al., 2016). Contigs were placed on the 16 linkage groups of *I. typographus* (UJ_Ityp_2.0) with minimap2 (-x asm20), assigning each contig to the linkage group with most aligned bases (MAPQ ≥ 5).

### 5.4 Repeat and gene annotation

A de novo repeat library was built with RepeatModeler v2.0.9 (Flynn et al., 2020) within Earl Grey v7.3.1 (Baril et al., 2024), including long terminal repeat (LTR) retrotransposon structural discovery, and classified with RepeatClassifier against Dfam 4.0 (Storer et al., 2021) using RepeatMasker v4.2.4. The library was curated by identifying transposable-element (TE) protein domains with TEsorter v1.5.1 (rexdb-metazoa; Zhang et al., 2022) and removing unclassified families that matched non-TE proteins of the *Tribolium castaneum* proteome in DIAMOND v2.2.6 blastx searches (--very-sensitive, e-value 10^−10^; Buchfink et al., 2021). TEs were annotated and the genome soft-masked with Earl Grey seeded with the curated library and the Dfam Arthropoda set, discarding annotations shorter than 100 bp. Protein-coding genes were predicted with BRAKER3 (BRAKER v3.0.8; Gabriel et al., 2024), combining GeneMark-ETP, AUGUSTUS (Stanke et al., 2006) and TSEBRA with protein evidence from the OrthoDB v12 Arthropoda partition (Tegenfeldt et al., 2025) and the *T. castaneum* proteome (GCF_000002335.3). Proteins were functionally annotated by orthology with eggNOG-mapper v2.1.13 (Cantalapiedra et al., 2021).

### 5.5 Read mapping: conspecific versus heterospecific reference

All 200 libraries were mapped with BWA-MEM2 (-M -T 30; Vasimuddin et al., 2019) to the unmasked IA6 assembly (BWA-MEM2 treats soft-masked bases like any other) and to *I. typographus* UJ_Ityp_2.0 (Powell et al., 2021; Nadachowska-Brzyska et al., 2026). Primary mapped and properly paired proportions were obtained with SAMtools v1.22.1 flagstat (Danecek et al., 2021) and compared with paired Wilcoxon signed-rank tests, because each library was mapped to both references and proportions were not normally distributed. To identify the source of unmapped reads in ZW libraries, 50 randomly selected unmapped reads per library from all 15 ZW libraries and two well-mapped AF libraries (controls) were compared with the NCBI nucleotide (nt) database using megablast in the Basic Local Alignment Search Tool (BLAST+; Camacho et al., 2009), keeping the best hit per read (e-value < 10□¹□).

### 5.6 Variant calling and filtering

Per-sample genomic variant call format (gVCF) files were produced with the Genome Analysis Toolkit (GATK) v4.6.2.0 HaplotypeCaller (-ERC GVCF, minimum base and mapping quality 20; McKenna et al., 2010), combined with CombineGVCFs and jointly genotyped with GenotypeGVCFs in 16 parallel contig shards. Genotypes were called assuming diploidy for all beetles, because ploidy was unknown before analysis; ploidy was therefore inferred from raw allelic read depths rather than from genotype calls, and analyses of diversity and differentiation were restricted to sexual (diploid) beetles. Duplicate marking and base-quality recalibration were omitted because paired ddRAD fragments from one locus share start coordinates by design. Biallelic single-nucleotide polymorphisms (SNPs) were hard-filtered on quality by depth (QD < 2), Fisher strand bias (FS > 60), strand odds ratio (SOR > 3), root-mean-square mapping quality (MQ < 40), rank-sum tests comparing mapping quality and read position between alternative and reference alleles (MQRankSum < −12.5, ReadPosRankSum < −8), and genotypes with depth < 5 or quality < 20 were set to missing. Per-individual missingness was measured on sites genotyped in ≥ 50% of all 200 beetles, and individuals with > 50% missing genotypes were removed before site filtering. Sites were then required to be called in ≥ 80% of retained individuals, to have a minor-allele count ≥ 3 and a total depth below the mean plus three standard deviations. To remove collapsed paralogues, sites heterozygous in more than half of the genotyped individuals were excluded (McKinney et al., 2017). For structure analyses one SNP per 1 kb was retained. A lenient set retained all 200 beetles at sites called in ≥ 50% of non-ZW individuals, for ZW-focused tests.

### 5.7 Detection of clonal lineages and ploidy signal

Pairwise kinship was estimated with the KING-robust estimator (Manichaikul et al., 2010), which remains unbiased under population structure and identifies duplicate samples and monozygotic twins, the genetic equivalent of clonemates. Identity-by-state (IBS) was computed as the proportion of identical genotypes at co-genotyped sites; both were estimated on the unlinked set. Lineages were defined from KING-robust kinship; IBS, which makes no assumption about ploidy, was used as a complementary measure of genotype identity and in sensitivity tests. Pairs with kinship > 0.354, the threshold for duplicate samples or monozygotic twins, were treated as clonemates; clonal lineages were defined as connected components of this network and correspond to multilocus lineages (Arnaud-Haond et al., 2007). Differences in clone frequency among forests were tested with a binomial generalised linear mixed model (GLMM: clonal vs sexual ∼ forest + (1 | trap); lme4, Bates et al., 2015), comparing models with and without forest by likelihood ratio and by a permutation test that shuffled forest labels among traps (999 permutations); ZW (three beetles) was excluded, and the test was repeated without SO, which contained no clones. Clone frequency in the two western trapped forests (OF, SF) was compared with that in the four north-eastern and central trapped forests (AF, BF, KF, HM) with the same model. As a ploidy signal, the minor-allele read fraction min(ref, alt)/depth was computed at heterozygous genotype calls with depth ≥ 12; diploid heterozygotes are expected near 0.5 and triploid AAB genotypes near 1/3 (Gompert & Mock, 2017; Weiß et al., 2018). Per-individual medians were compared between clonal and sexual beetles with a Wilcoxon rank-sum test. For each beetle, the log-likelihood ratio of a triploid versus a diploid model of read counts at heterozygous calls (folded binomial with p = 1/3 or 1/2 and a 5% uniform error component) was computed independently of lineage assignment.

Robustness of lineage assignment was assessed by varying the kinship (0.25–0.45) and IBS (0.93–0.97) thresholds; by resampling 50% and 25% of unlinked SNPs (100 replicates each); by repeating the analysis with all 33,682 SNPs, with genotypes of depth ≥ 10 with sites called in ≥ 95% of beetles, and after relaxing (75%) or omitting the excess-heterozygosity filter; and by cross-tabulating lineages against ADMIXTURE clusters of the independent de novo Stacks dataset (Section 5.9). Agreement with the reference assignment was measured with the adjusted Rand index (ARI; 1 = identical lineages), treating sexual beetles as singletons. To check for chaining through intermediate individuals, kinship was examined for all pairs within each lineage, and lineages were re-identified after excluding putative mixed samples. Genotyping error was estimated as the genotype mismatch rate between members of the same lineage, by read depth. Clonal inheritance was tested by the proportion of sites heterozygous in all members of random sets of five beetles from a lineage, compared with random sets of five sexual beetles (200 sets). Possible cross-sample contamination was screened by the fraction of heterozygous calls with a minor-allele fraction < 0.15. Ploidy was also assessed with nQuire (Weiß et al., 2018) from read base frequencies in each BAM file (minimum depth 10, mapping quality ≥ 20, with denoising), comparing the likelihoods of diploid, triploid and tetraploid models.

### 5.8 Population structure, diversity and differentiation

Principal component analysis (PCA) used allele-frequency-standardised genotypes (Patterson et al., 2006); variance in each principal component explained by site and per-individual missingness was quantified by linear models. Discriminant analysis of principal components (DAPC; adegenet; Jombart, 2008; Jombart et al., 2010) used sites as prior groups with cross-validated selection of retained components. Ancestry was estimated with sparse non-negative matrix factorisation (sNMF) in LEA (Frichot et al., 2014; Frichot & François, 2015), which estimates individual ancestry coefficients without assuming Hardy–Weinberg or linkage equilibrium and is therefore suited to samples containing clones, for K = 1–10 (all beetles) and K = 1–6 (sexual beetles), ten replicates per K, α = 10, choosing the K with lowest mean cross-entropy. Observed (*H*_O_) and expected (*H*_E_) heterozygosity and the inbreeding coefficient (*F*_IS_) were computed per site after rarefaction to the smallest sample (100 subsamples), and pairwise fixation index (*F*_ST_) used the Hudson estimator (Bhatia et al., 2013) with 95% intervals from a contig-block bootstrap (200 replicates). Because clones violate random mating, diversity, *F*_ST_ and sNMF were repeated on sexual beetles only, for sites with at least five sexual individuals (AF, BF, HM, KF, SK, SO; rarefied to n = 5). Differences between SO and other beetles in individual heterozygosity were tested by permutation (9,999 permutations). Global differentiation among sexual beetles was tested by permuting beetles among sites (999 permutations), and site discrimination by cross-validated DAPC (30 replicates, 90% training set).

### 5.9 Comparison datasets

Two datasets generated with standard pipelines were analysed for comparison. A heterospecific-reference set was called with GATK from *I. typographus* alignments after Picard MarkDuplicates, filtered to PASS sites with allele frequency ≥ 0.03 and missingness ≤ 0.20, and individuals with > 50% missing genotypes were excluded with PLINK (Chang et al., 2015). A de novo set was built with Stacks v2.68 (Catchen et al., 2013; Rochette et al., 2019) (denovo_map.pl, M = 2, m = 3, n = 2; populations p = 2, r = 0.80) on 180 libraries, after excluding all 15 ZW libraries and five low-yield libraries; population structure was analysed with PCA, DAPC and ADMIXTURE (Alexander et al., 2009).

### 5.10 Data analysis

Analyses used R (R Core Team, 2025) with the packages adegenet, data.table, ggplot2, LEA and lme4; estimators of kinship, identity-by-state, diversity and *F*_ST_ were implemented in base R.

## Acknowledgements

We thank Adam Sturm (Deep Biotech Solutions Ltd., Hungary) for genome assembly and annotation. This study was funded by the National Science Centre, Poland (grant 2021/43/B/NZ9/00991) and the Polish Ministry of Science and Higher Education (grant 900301). The funders had no role in study design, data collection, analysis, interpretation or writing.

Claude Opus 5.5 (Anthropic; claude.ai) was used between October and December 2026. It was used (i) to draft and debug shell and R scripts for the BLAST screening of unmapped reads (Sections 5.5 and 2.2) and the figure scripts (Figure 3, Figure S10); (ii) to substantially edit the language of the Abstract, Introduction, Discussion and Experimental Procedures, and to shorten and reformat the text to the journal format; and (iii) to format the reference list and in-text citations in APA style and check that they matched. Claude did not generate data, results or conclusions. All scripts were run by the authors on their own computers and server, and every output was checked against the raw data and log files. All edited text was read and corrected by the authors, and every reference was checked against the original publication and its DOI. The study involves no human-subject, personal or proprietary data. Only manuscript text, scripts and summary outputs were shared with the tool, not raw sequence data, and the account setting allowing Anthropic to use conversations for model training was turned off. The authors take full responsibility for the content.

## Data availability statement

Raw Oxford Nanopore and ddRAD reads are deposited in the NCBI Sequence Read Archive under BioProject PRJNA1552592 (BioSample SAMN64510170 for isolate IA6).

## Ethics approval statement

Collection in protected areas was carried out under permits from the Polish Ministry of Environment (DOP-1.61.61.2021.TP 1516071.4994962.3977511 and DOP-1.61.61.2021.TP 1516071.4994586.3977515), the General Directorate of Environmental Protection (DZP-WF.6401.68.2021.AS) and the Regional Directorates of Environmental Protection in Białystok (WPN.6205.74.2021.MM), Rzeszów (WPN.6205.116.2021.MP.2 and WPN.6205.114.2021.ŁL.2), Kielce (WPN.I.6205.1.49.2021.EJP.2) and Wrocław (WPN.6205.143.2021.AR). Research on insects does not require ethical approval under Polish law.

## Author Contributions (CRediT)

**Rama Sarvani Krovi:** Conceptualization; Data curation; Formal analysis; Visualization; Writing – original draft. **Aleksander Dziuk:** Conceptualization; Data curation; Funding acquisition. **Nermeen R. Amer:** Writing – review & editing. **Alicja Wierzbicka:** Data Curation. **Radosław Plewa:** Conceptualization; Data curation; Funding acquisition. **Marcin Kadej:** Sampling. **Tomasz Jaworski:** Sampling; Writing – review & editing. **Adrian Smolis:** Sampling. **Maria Oczkowicz:** Data Curation; Funding acquisition **Łukasz Kajtoch:** Data curation; Funding acquisition; Writing – review & editing. All authors approved the final manuscript.

## Supporting information

**Table S1.** Placement of *Ips acuminatus* IA6 contigs on the 16 linkage groups (LG) of the chromosome-level *Ips typographus* assembly (UJ_Ityp_2.0). Contigs were aligned with minimap2 (-x asm20) and assigned to the linkage group receiving most aligned bases (MAPQ ≥ 5). LG length, length of the *I. typographus* linkage group; IA6 placed, total length of IA6 contigs assigned to it; Ratio, IA6 placed / LG length; Aligned coverage, *I. typographus* bases covered by IA6 alignments.

| **LG** | **LG length (Mb)** | **IA6 placed (Mb)** | **Ratio** | **Contigs** | **Aligned coverage (Mb)** | **Stacking** |
|---|---|---|---|---|---|---|
| LG1 | 31.1 | 45.7 | 1.47 | 1,786 | 18.9 | 1.29 |
| LG2 | 26.5 | 27.8 | 1.05 | 1,004 | 16.7 | 1.18 |
| LG3 | 22.5 | 23.5 | 1.04 | 839 | 11.9 | 1.19 |
| LG4 | 14.4 | 15.3 | 1.06 | 315 | 12.4 | 1.06 |
| LG5 | 14.5 | 12.3 | 0.85 | 412 | 6.6 | 1.18 |
| LG6 | 12.1 | 12.4 | 1.02 | 187 | 10.7 | 1.05 |
| LG7 | 9.6 | 11.0 | 1.15 | 328 | 5.3 | 1.13 |
| LG8 | 8.7 | 11.0 | 1.27 | 364 | 5.8 | 1.17 |
| LG9 | 9.9 | 10.3 | 1.05 | 248 | 6.6 | 1.10 |
| LG10 | 8.1 | 7.2 | 0.89 | 271 | 3.2 | 1.17 |
| LG11 | 11.0 | 9.7 | 0.88 | 251 | 6.4 | 1.07 |
| LG12 | 10.6 | 8.0 | 0.75 | 395 | 1.9 | 1.41 |
| LG13 | 7.8 | 6.2 | 0.79 | 282 | 1.9 | 1.30 |
| LG14 | 7.1 | 3.4 | 0.48 | 139 | 1.0 | 1.31 |
| LG15 | 9.5 | 8.6 | 0.90 | 487 | 1.2 | 1.72 |
| LG16 | 9.6 | 9.8 | 1.01 | 105 | 9.0 | 1.04 |

Stacking: aligned IA6 bases per covered *I. typographus* base (MAPQ ≥ 20, primary alignments).

**Table S2.** Variant filtering steps for the ddRAD dataset of 200 *Ips acuminatus* beetles aligned to the conspecific IA6 reference, with the number of beetles and SNPs retained after each step.

| **Step** | **Beetles** | **SNPs** | **Criterion** |
|---|---|---|---|
| Raw joint genotyping | 200 | 1,285,424 | All variant records |
| Biallelic SNPs, hard filters, genotype masking | 200 | 568,586 | QD < 2, FS > 60, SOR > 3, MQ < 40, MQRankSum < −12.5, ReadPosRankSum < −8; DP < 5 or GQ < 20 set missing |
| Sites for individual missingness | 200 | 85,817 | Called in ≥ 50% of beetles |
| Main set | 176 | 37,552 | ≤ 50% missing per beetle; site call rate ≥ 0.80; MAC ≥ 3; depth ≤ mean + 3 SD |
| Main set, excess heterozygosity removed | 176 | 33,682 | Sites heterozygous in > 50% of beetles removed (3,870) |
| Unlinked set | 176 | 4,278 | One SNP per 1 kb; excess-heterozygosity sites removed (426) |
| Lenient all-sample set | 200 | 82,341 | Called in ≥ 50% of non-ZW beetles; excess-heterozygosity sites removed (5,941) |

**Table S3.** Assignment of the 176 retained *Ips acuminatus* beetles to clonal lineages C1–C5 (connected components of pairs with KING-robust kinship > 0.354); all other beetles are classed as sexual. Sample codes are Ia + forest code + sub-site letter + beetle number (e.g. IaAFa3). Forest codes: AF, Augustów Forest; BF, Białowieża Forest; HM, Holy Cross Mountains; KF, Knyszyn Forest; KO, Koło Forest District; OF, Oder Forest; SF, Silesian Forest; SK, Skierniewice Forest District; SO, Sobibór Forest District; ZW, Zwoleń Forest District.

| **Lineage** | **Beetles** |
|---|---|
| C1 | IaAFa3, IaAFa5, IaAFb2, IaAFb3, IaAFb5, IaAFc1, IaAFd2, IaAFd4, IaAFd5, IaAFe3, IaAFe4, IaAFf4, IaAFf5, IaAFg1, IaAFg4, IaBFa5, IaBFb1, IaBFb3, IaBFc1, IaBFc2, IaBFc3, IaBFc4, IaBFc5, IaBFd2, IaBFd5, IaHMa4, IaHMb2, IaHMc1, IaHMc3, IaKFa4, IaKFa5, IaKFb1, IaKFb2, IaKFb3, IaKFb4, IaKFc2, IaKFd2, IaKFd3, IaKFd4, IaKFe1, IaKFe2, IaKFe5, IaKFf4, IaKOa1, IaKOb2, IaKOb3, IaOFa2, IaOFa3, IaOFb1, IaOFb2, IaOFb3, IaOFc3, IaOFc5, IaSFb3, IaSKc5, IaZWb3, IaZWb5 |
| C2 | IaAFg2, IaAFg5, IaHMb5, IaKOa3, IaKOb5, IaKOc2, IaOFc1, IaOFc2, IaOFc4, IaOFd4, IaOFd5, IaOFe1, IaOFe2, IaOFe5, IaSFa5, IaSKa1 |
| C3 | IaHMa2, IaHMb1, IaHMb3, IaHMd1, IaHMd2, IaOFa1, IaOFa4, IaOFd1, IaSKb1, IaSKb4, IaSKc3 |
| C4 | IaKOb4, IaOFb4, IaOFb5, IaOFe3, IaSFa2, IaSFa3, IaSKb2, IaSKc4, IaZWb1 |
| C5 | IaKOa4, IaSKb5 |
| Sexual | IaAFa1, IaAFa2, IaAFa4, IaAFb1, IaAFb4, IaAFc2, IaAFc3, IaAFc4, IaAFc5, IaAFd1, IaAFd3, IaAFe1, IaAFe2, IaAFe5, IaAFf1, IaAFf2, IaAFf3, IaAFg3, IaBFa1, IaBFa2, IaBFa3, IaBFa4, IaBFb2, IaBFb4, IaBFb5, IaBFd1, IaBFd3, IaBFd4, IaHMa1, IaHMa3, IaHMa5, IaHMb4, IaHMc2, IaHMc4, IaHMc5, IaHMd3, IaHMd4, IaHMd5, IaKFa1, IaKFa2, IaKFa3, IaKFb5, IaKFc1, IaKFc3, IaKFc4, IaKFc5, IaKFd1, IaKFd5, IaKFe3, IaKFe4, IaKFf1, IaKFf2, IaKFf3, IaKFf5, IaKOa5, IaKOb1, IaKOc3, IaOFa5, IaOFe4, IaSFa1, IaSFa4, IaSFb1, IaSKa2, IaSKa3, IaSKa4, IaSKa5, IaSKc2, IaSOa1, IaSOa2, IaSOa4, IaSOa5, IaSOb1, IaSOb2, IaSOb3, IaSOb4, IaSOb5, IaSOc1, IaSOc2, IaSOc3, IaSOc4, IaSOc5 |

**Table S4.** Proportion of variance (R²) in the first four principal components (PCA of 176 *Ips acuminatus* beetles, 4,278 unlinked SNPs) explained by forest of origin and by per-individual genotype missingness, from linear models.

| **PC** | **Site R<sup>2</sup>** | **Site P** | **Missingness R<sup>2</sup>** | **Missingness P** |
|---|---|---|---|---|
| PC1 | 0.175 | 1.6 × 10<sup>−4</sup> | 0.175 | 7.7 × 10<sup>−9</sup> |
| PC2 | 0.098 | 0.042 | 0.004 | 0.42 |
| PC3 | 0.129 | 0.0052 | 0.005 | 0.34 |
| PC4 | 0.307 | 5.2 × 10<sup>−10</sup> | 0.025 | 0.037 |

**Table S5.** Robustness of clonal-lineage assignment and ploidy inference in *Ips acuminatus* (176 beetles). Each check was compared with the reference assignment (KING-robust kinship > 0.354, 4,278 unlinked SNPs).

| **Check** | **Result** |
|---|---|
| Kinship threshold 0.354 / 0.40 / 0.45 | 5 / 5 / 4 lineages; 95 / 94 / 81 clonal beetles; ARI 1 / 0.995 / 0.853 |
| Kinship threshold 0.25–0.30 | C1 and C2 linked through one mixed sample; ARI 0.735 |
| IBS threshold 0.93 / 0.95 / 0.97 | ARI 1 / 0.992 / 0.947 |
| SNP resampling, 50% (100 replicates) | Median ARI 1 (minimum 1); 95–97 clonal beetles |
| SNP resampling, 25% (100 replicates) | Median ARI 1 (minimum 0.978); 95–99 clonal beetles |
| All main SNPs (33,682) | ARI 1 |
| Genotypes with depth ≥ 10 | ARI 1 |
| Sites called in ≥ 95% of beetles (17,420) | ARI 1 |
| Within-lineage mismatch, depth 5–9× / ≥ 30× | 5.3% / 1.9% (overall 2.2%) |
| Sites heterozygous in all of 5 beetles | Lineages 8.2–12.8%; sexual beetles ≤ 0.3% |
| Ploidy likelihood: triploid-like | Clonal 95/95; sexual 8/81 (Fisher *P* = 7 × 10<sup>−41</sup>) |
| Low-fraction alleles (< 0.15) at heterozygous calls | Median 0.071 in clonal and sexual beetles; no outliers |
| Missingness, clonal vs sexual | Median 2.8% vs 8.9% (Wilcoxon *P* = 3 × 10<sup>−18</sup>) |
| Sexual beetles: global *F*<sub>ST</sub> | 0.021 (permutation *P* = 0.003) |
| Sexual beetles: DAPC assignment | 54% (chance 17%) |
| Stacks ADMIXTURE vs lineages | Lineages C1–C4 each in one cluster (Table S7) |
| Excess-heterozygosity filter 0.75 / none | 5 / 5 lineages; 96 / 96 clonal beetles; ARI 0.982 / 0.982 |
| Kinship within lineages (all pairs) | All pairs > 0.354 (minimum 0.356–0.419); maximum between lineages 0.205 |
| Excluding the two mixed samples (threshold 0.354 / 0.30) | 5 / 6 lineages; C1 and C2 separate; ARI 1 / 1 |
| nQuire Δ log-likelihood (triploid − diploid) | Clonal median 2,885 vs sexual 20,752 (Wilcoxon *P* < 10<sup>−15</sup>); non-diploid best model 30/95 vs 2/80 |
| Clone frequency among forests (binomial GLMM, trap as random effect) | χ<sup>2</sup> = 33.6, df = 8, *P* < 0.001; without SO χ<sup>2</sup> = 16.1, df = 7, *P* = 0.024; trap variance ≈ 0; trap-level permutation *P* = 0.001 |

ARI, adjusted Rand index relative to the assignment at kinship 0.354 (1 = identical; sexual beetles treated as singletons).

**Table S6.** Pairwise *F*_ST_ (Hudson estimator) among sexual *Ips acuminatus* beetles from the six forests with at least five sexual beetles, with 95% intervals from a contig-block bootstrap (200 replicates). Forest codes: AF, Augustów Forest; BF, Białowieża Forest; HM, Holy Cross Mountains; KF, Knyszyn Forest; SK, Skierniewice Forest District; SO, Sobibór Forest District.

| **Pair** | **F<sub>ST</sub>** | **95% interval** |
|---|---|---|
| SK–SO | 0.0305 | 0.0265–0.0345 |
| HM–SK | 0.0302 | 0.0270–0.0333 |
| BF–SK | 0.0266 | 0.0231–0.0296 |
| HM–SO | 0.0254 | 0.0232–0.0271 |
| KF–SK | 0.0247 | 0.0218–0.0281 |
| AF–SK | 0.0231 | 0.0195–0.0267 |
| BF–HM | 0.0198 | 0.0176–0.0220 |
| HM–KF | 0.0194 | 0.0173–0.0212 |
| BF–SO | 0.0192 | 0.0170–0.0216 |
| KF–SO | 0.0182 | 0.0162–0.0204 |
| AF–HM | 0.0181 | 0.0162–0.0206 |
| AF–SO | 0.0173 | 0.0155–0.0196 |
| BF–KF | 0.0135 | 0.0119–0.0157 |
| AF–BF | 0.0128 | 0.0108–0.0149 |
| AF–KF | 0.0106 | 0.0095–0.0120 |

**Table S7.**
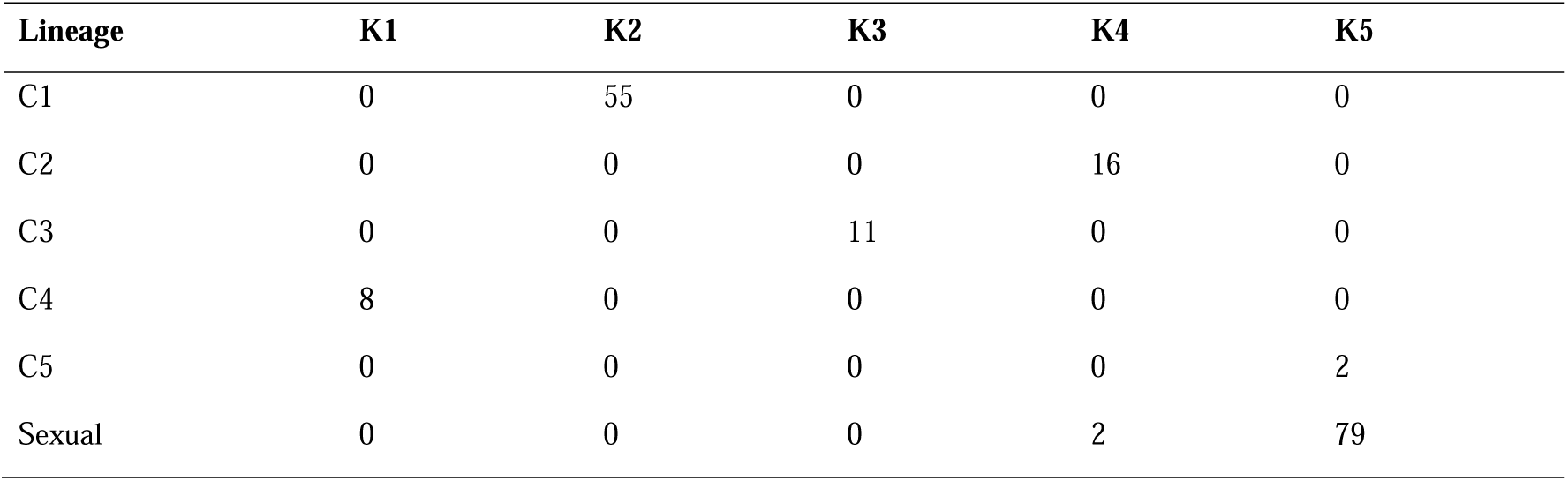
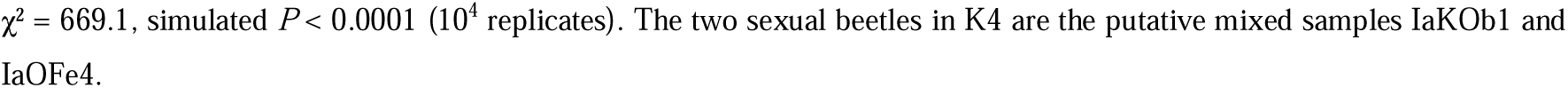
Cross-tabulation of clonal lineages identified with the IA6 reference (rows) against ADMIXTURE clusters K1–K5 of the independent de novo Stacks dataset (columns; each beetle assigned to the cluster with its highest membership), for the 173 *Ips acuminatus* beetles present in both datasets.

| **Lineage** | **K1** | **K2** | **K3** | **K4** | **K5** |
|---|---|---|---|---|---|
| C1 | 0 | 55 | 0 | 0 | 0 |
| C2 | 0 | 0 | 0 | 16 | 0 |
| C3 | 0 | 0 | 11 | 0 | 0 |
| C4 | 8 | 0 | 0 | 0 | 0 |
| C5 | 0 | 0 | 0 | 0 | 2 |
| Sexual | 0 | 0 | 0 | 2 | 79 |

χ<sup>2</sup> = 669.1, simulated *P* < 0.0001 (10<sup>4</sup> replicates). The two sexual beetles in K4 are the putative mixed samples IaKOb1 and IaOFe4.

**Table S8.** Sampling sub-sites of *Ips acuminatus* with coordinates, locality, forest type, collection method and date, and the number of beetles sequenced, retained after missingness filtering, and assigned to clonal lineages. Sub-sites are pheromone traps (AF, BF, HM, KF, OF, SF) or rearing sub-samples (KO, SK, ZW) and outbreak collections (SO). Forest codes: AF, Augustów Forest; BF, Białowieża Forest; HM, Holy Cross Mountains; KF, Knyszyn Forest; KO, Koło Forest District; OF, Oder Forest; SF, Silesian Forest; SK, Skierniewice Forest District; SO, Sobibór Forest District; ZW, Zwoleń Forest District. FD, Forest District.

| **Site** | **Sub-site** | **Lat. (N)** | **Long. (E)** | **Locality** | **Forest type** | **Collection method** | **Date** | **Seq.** | **Ret.** | **Clon.** |
|---|---|---|---|---|---|---|---|---|---|---|
| AF | AF-a | 53.9007 | 23.2199 | Płaska FD, Gorczyca, compartment 282b | Managed | Pheromone trap | 2023 | 5 | 5 | 2 |
| AF | AF-b | 53.9255 | 23.2311 | Płaska FD, Gorczyca, compartment 264c | Managed | Pheromone trap | 2023 | 5 | 5 | 3 |
| AF | AF-c | 53.9195 | 23.2350 | Płaska FD, Gorczyca, compartment 276c | Managed | Pheromone trap | 2023 | 5 | 5 | 1 |
| AF | AF-d | 53.8966 | 23.3318 | Płaska FD, Sówki, compartment 400a | Managed | Pheromone trap | 2023 | 5 | 5 | 3 |
| AF | AF-e | 53.9333 | 23.3149 | Płaska FD, Sówki, compartment 347b | Managed | Pheromone trap | 2023 | 5 | 5 | 2 |
| AF | AF-f | 53.9598 | 23.5108 | Pomorze FD, Szlamy, compartment 1024d | Managed | Pheromone trap | 2023 | 5 | 5 | 2 |
| AF | AF-g | 53.8866 | 23.2276 | Płaska FD, Pobojne, compartment 5f | Managed | Pheromone trap | 2023 | 5 | 5 | 4 |
| BF | BF-a | 52.6383 | 23.5499 | Hajnówka FD, Długi Bród, compartment 594Cb | Primeval (not protected) | Pheromone trap | 2023 | 5 | 5 | 1 |
| BF | BF-b | 52.7230 | 23.6073 | Hajnówka FD, Kryniczka, compartment 385Ab | Primeval (protected) | Pheromone trap | 2023 | 5 | 5 | 2 |
| BF | BF-c | 52.6865 | 23.7162 | Hajnówka FD, Czerlonka, compartment 468Er | Primeval (not protected) | Pheromone trap | 2023 | 5 | 5 | 5 |
| BF | BF-d | 52.6775 | 23.8097 | Białowieża FD, Grudki, compartment 497Dc | Primeval (not protected) | Pheromone trap | 2023 | 5 | 5 | 2 |
| HM | HM-a | 51.0757 | 20.7652 | Suchedniów FD, Jastrzębia, compartment 176l | Primeval (not protected) | Pheromone trap | 2023 | 5 | 5 | 2 |
| HM | HM-b | 50.8856 | 21.0789 | Świętokrzyski National Park, Serwis, compartment 25c | Primeval (protected) | Pheromone trap | 2023 | 5 | 5 | 4 |
| HM | HM-c | 50.8858 | 21.0717 | Świętokrzyski National Park, Serwis, compartment 26a | Primeval (protected) | Pheromone trap | 2023 | 5 | 5 | 2 |
| HM | HM-d | 50.8677 | 21.0635 | Świętokrzyski National Park, Nowa Słupia, compartment 278a | Primeval (protected) | Pheromone trap | 2023 | 5 | 5 | 2 |
| KF | KF-a | 53.1451 | 23.7970 | Waliły FD, Skroblaki, compartment 195c | Managed | Pheromone trap | 2023 | 5 | 5 | 2 |
| KF | KF-b | 53.1489 | 23.7933 | Waliły FD, Smolarnia, compartment 196a | Managed | Pheromone trap | 2023 | 5 | 5 | 4 |
| KF | KF-c | 53.1274 | 23.3386 | Dojlidy FD, Majówka, compartment 97i | Managed | Pheromone trap | 2023 | 5 | 5 | 1 |
| KF | KF-d | 53.2802 | 23.3564 | Czarna Białostocka FD, Budzisk, compartment 125g | Managed | Pheromone trap | 2023 | 5 | 5 | 3 |
| KF | KF-e | 53.1481 | 23.6824 | Waliły FD, Józefowo, compartment 121b | Managed | Pheromone trap | 2023 | 5 | 5 | 3 |
| KF | KF-f | 53.1514 | 23.8218 | Krynki FD, Kruszyniany, compartment 581j | Managed | Pheromone trap | 2023 | 5 | 5 | 1 |
| KO | KO-a | 52.29* | 18.73* | Koło FD, Lipie Góry (UTM CC49) | Managed | Reared from infested pine | 2 Sep 2023 | 5 | 4 | 3 |
| KO | KO-b | 52.29* | 18.73* | Koło FD, Lipie Góry (UTM CC49) | Managed | Reared from infested pine | 2 Sep 2023 | 5 | 5 | 4 |
| KO | KO-c | 52.29* | 18.73* | Koło FD, Lipie Góry (UTM CC49) | Managed | Reared from infested pine | 2 Sep 2023 | 5 | 2 | 1 |
| OF | OF-a | 51.0003 | 17.4480 | Oława FD, Kopalina, compartment 75j | Managed | Pheromone trap | 2023 | 5 | 5 | 4 |
| OF | OF-b | 50.9833 | 17.3780 | Oława FD, Oława, compartment 110b | Managed | Pheromone trap | 2023 | 5 | 5 | 5 |
| OF | OF-c | 51.0107 | 17.3993 | Oława FD, Kopalina, compartment 11f | Managed | Pheromone trap | 2023 | 5 | 5 | 5 |
| OF | OF-d | 50.7900 | 18.4411 | Lubliniec FD, Brzezinki, compartment 348c | Managed | Pheromone trap | 2023 | 5 | 3 | 3 |
| OF | OF-e | 51.0119 | 17.3989 | Oława FD, Kopalina, compartment 11b | Managed | Pheromone trap | 2023 | 5 | 5 | 4 |
| SF | SF-a | 51.3391 | 15.2616 | Węgliniec FD, Ołobok, compartment 44f | Managed | Pheromone trap | 2023 | 5 | 5 | 3 |
| SF | SF-b | 51.3263 | 15.4968 | Bolesławiec FD, Bukowy Las, compartment 198f | Managed | Pheromone trap | 2023 | 5 | 2 | 1 |
| SK | SK-a | 51.77* | 20.36* | Skierniewice FD, Julianów (UTM DC53) | Managed | Reared from infested pine | 2 Sep 2023 | 5 | 5 | 1 |
| SK | SK-b | 51.77* | 20.36* | Skierniewice FD, Julianów (UTM DC53) | Managed | Reared from infested pine | 2 Sep 2023 | 5 | 4 | 4 |
| SK | SK-c | 51.77* | 20.36* | Skierniewice FD, Julianów (UTM DC53) | Managed | Reared from infested pine | 2 Sep 2023 | 5 | 4 | 3 |
| SO | SO-a | 51.38* | 23.52* | Sobibór FD, Hańsk (UTM FB79) | Managed | Collected during outbreak | 29 Aug 2017 | 5 | 4 | 0 |
| SO | SO-b | 51.38* | 23.52* | Sobibór FD, Hańsk (UTM FB79) | Managed | Collected during outbreak | 29 Aug 2017 | 5 | 5 | 0 |
| SO | SO-c | 51.38* | 23.52* | Sobibór FD, Hańsk (UTM FB79) | Managed | Collected during outbreak | 29 Aug 2017 | 5 | 5 | 0 |
| ZW | ZW-a | 51.50* | 21.51* | Zwoleń FD, Dąbrowa (UTM EC30) | Managed | Reared from infested pine | 15 Sep 2023 | 5 | 0 | 0 |
| ZW | ZW-b | 51.50* | 21.51* | Zwoleń FD, Dąbrowa (UTM EC30) | Managed | Reared from infested pine | 15 Sep 2023 | 5 | 3 | 3 |
| ZW | ZW-c | 51.50* | 21.51* | Zwoleń FD, Dąbrowa (UTM EC30) | Managed | Reared from infested pine | 15 Sep 2023 | 5 | 0 | 0 |

\* Centre of the UTM 10 × 10 km square; exact coordinates of reared material were not recorded. Total: 200 beetles sequenced, 176 retained, 95 clonal.

**Figure S1.**
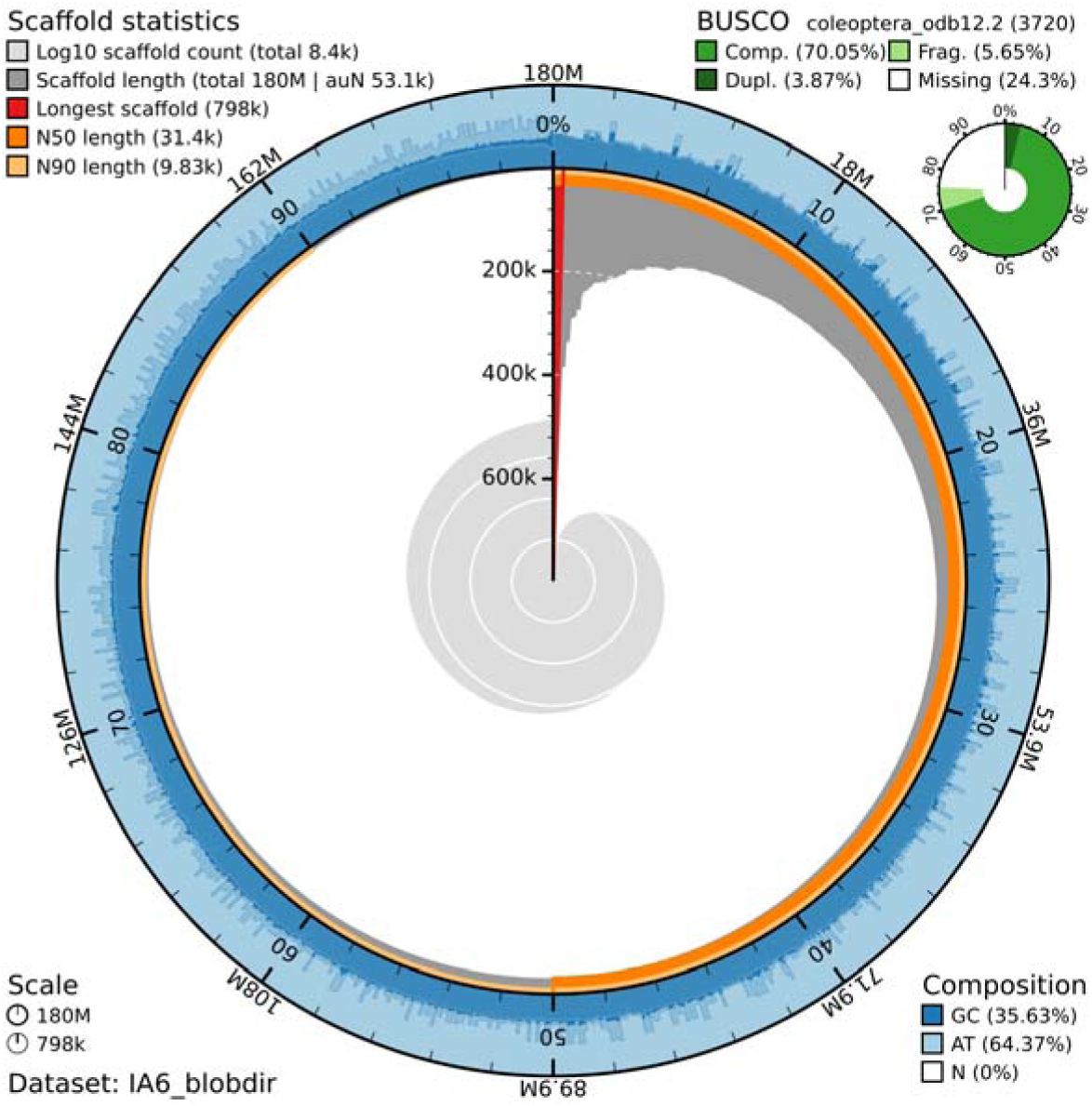
BlobToolKit (Challis et al., 2020) snail plot of the alternative hifiasm (--ont) primary-contig assembly of *Ips acuminatus* isolate IA6, built from the same ONT reads as the Flye assembly. The plot summarises total length (180 Mb), contig count (8.4k), N50 (31.4 kb), base composition and coleoptera_odb12 BUSCO completeness (70.1%).

**Figure S2.**
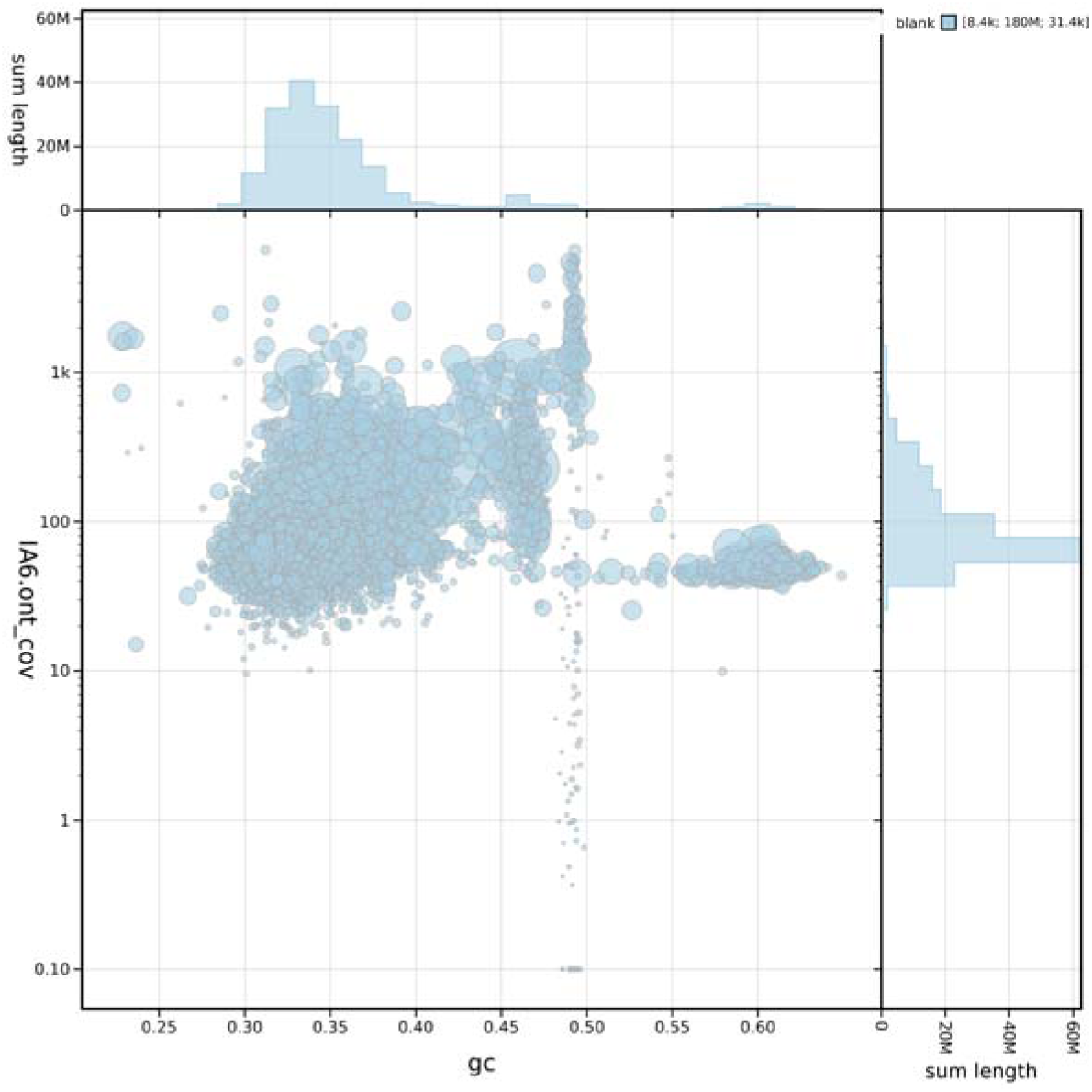
BlobToolKit GC–coverage plot of the hifiasm assembly of *Ips acuminatus* IA6. Each circle is a contig, positioned by GC content and ONT read coverage and scaled by length; marginal histograms show summed contig length. No taxonomic assignment was applied.

**Figure S3.**
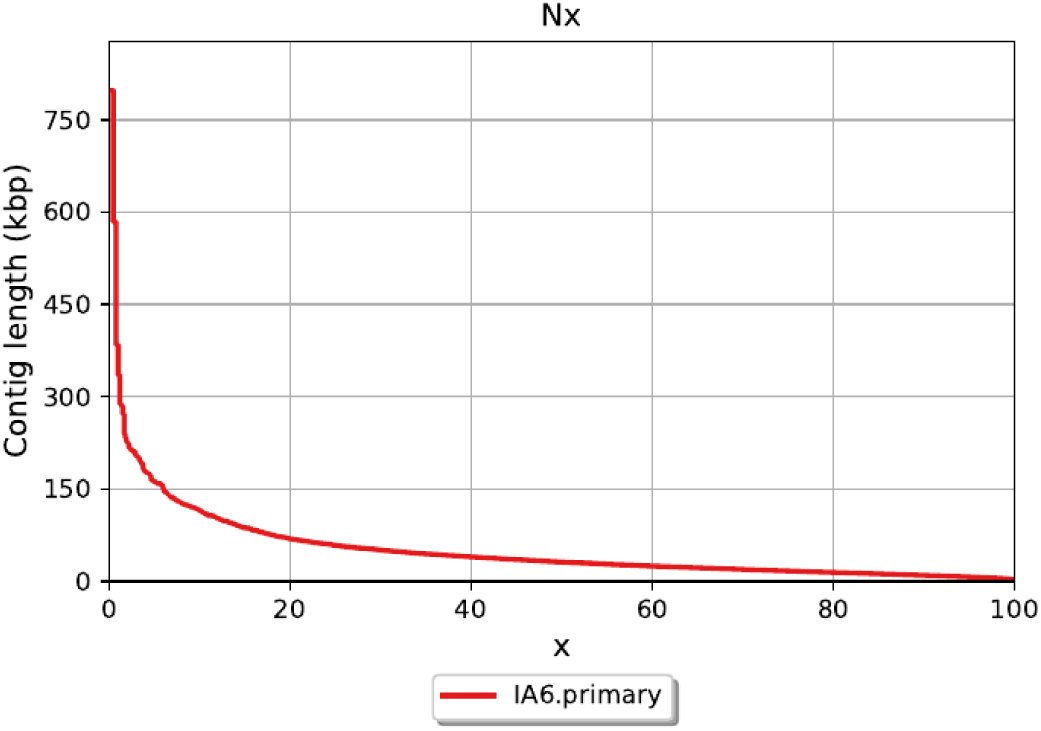
Nx curve of the hifiasm assembly of *Ips acuminatus* IA6 computed with QUAST (Gurevich et al., 2013): contig length (kb) at which x% of the assembly is contained in contigs of that length or longer.

**Figure S4.**
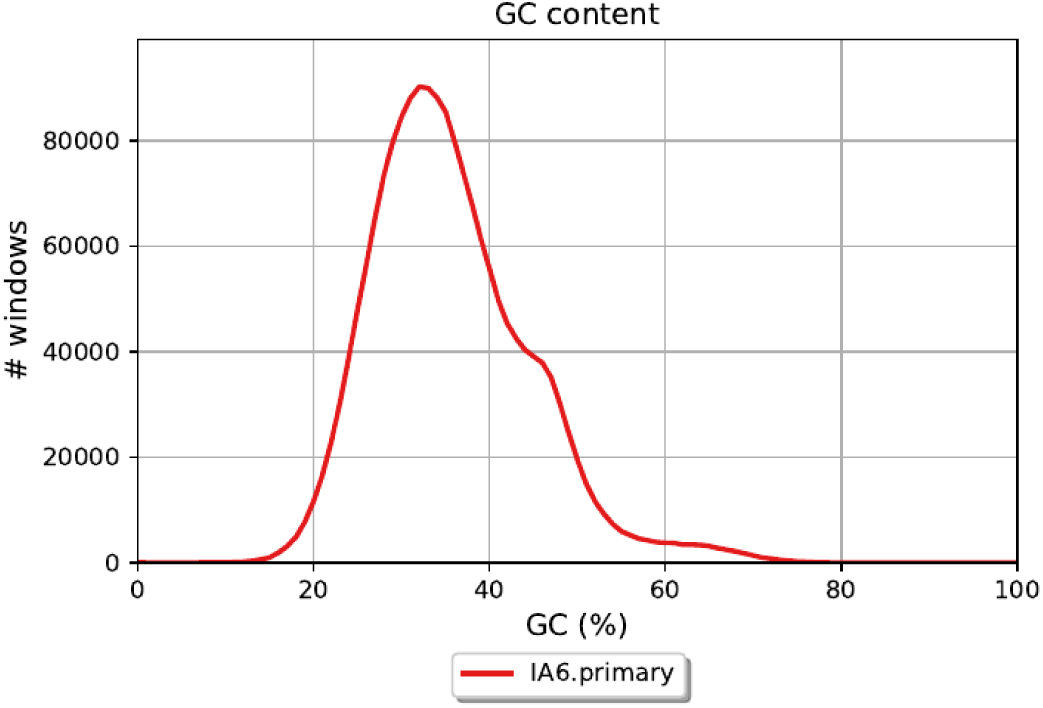
GC-content distribution of the hifiasm assembly of *Ips acuminatus* IA6 (QUAST; number of 100-bp windows per GC percentage).

**Figure S5.**
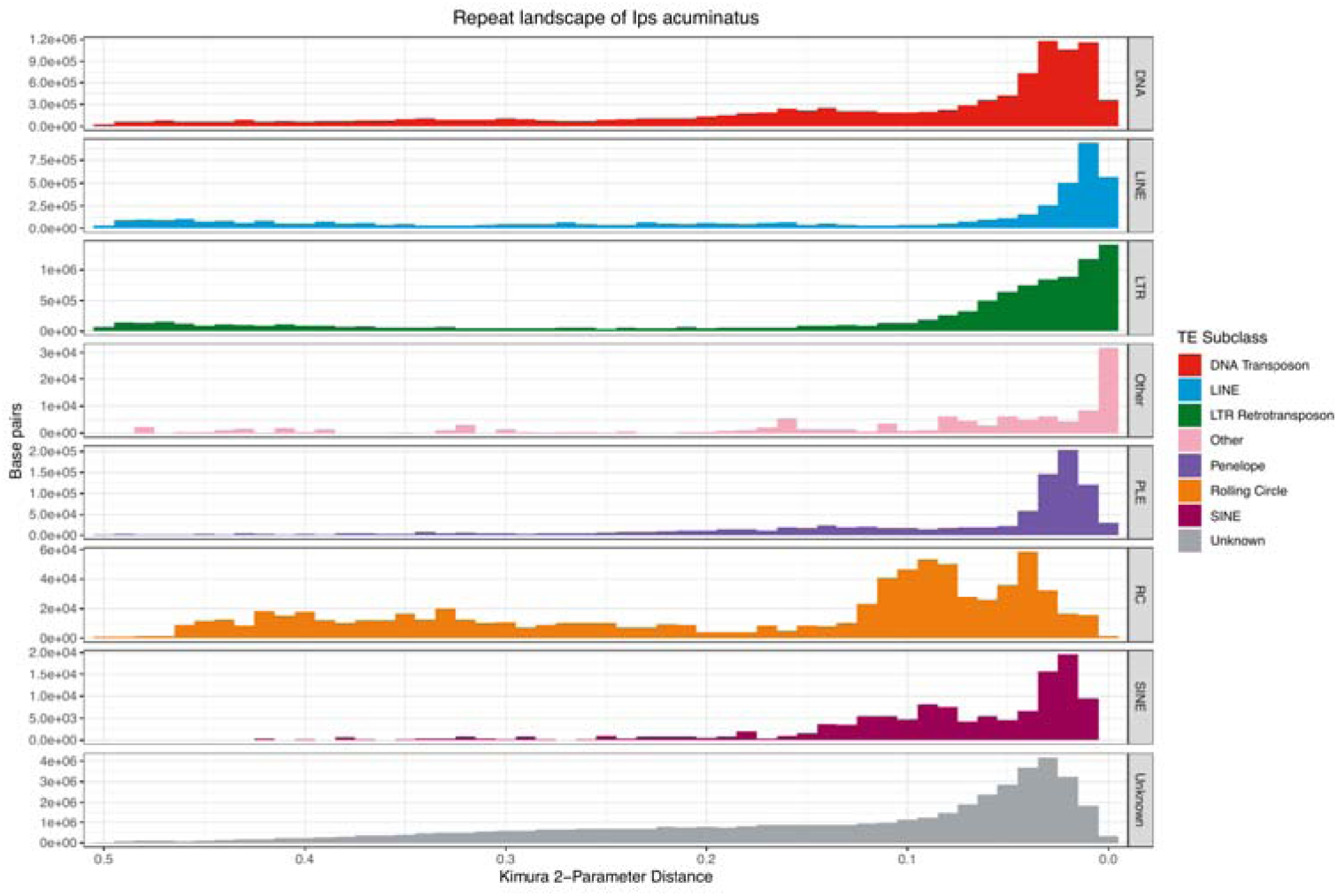
Repeat landscapes of the *Ips acuminatus* IA6 Flye assembly by transposable-element class (DNA transposons, LINE, LTR retrotransposons, Penelope-like elements (PLE), rolling-circle (RC), SINE, other and unknown). Bars show repeat-derived base pairs by Kimura two-parameter distance from the family consensus; low values indicate recent insertions.

**Figure S6.**
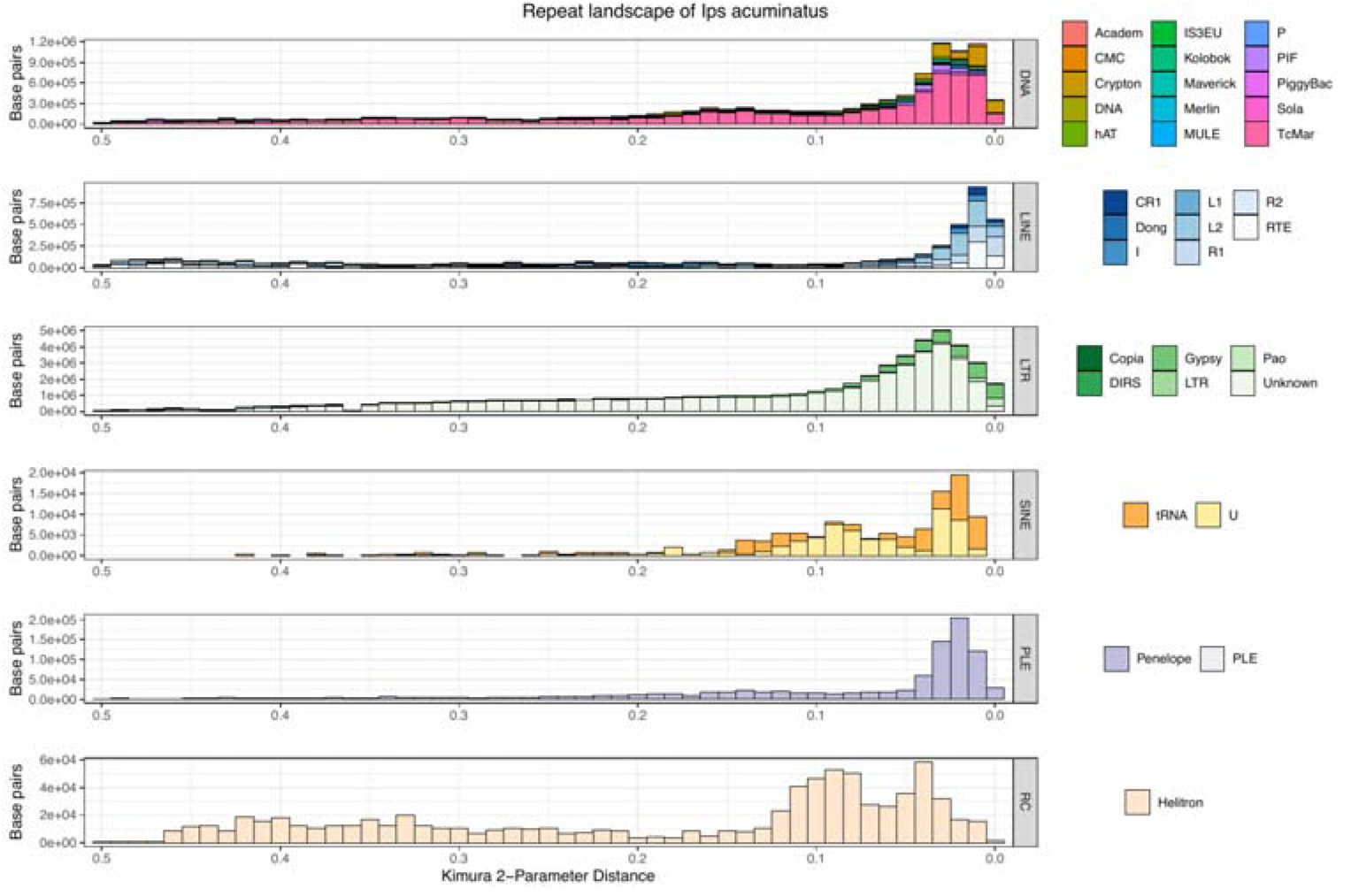
Repeat landscapes of the *Ips acuminatus* IA6 Flye assembly by transposable-element superfamily within each class, as in Figure S5.

**Figure S7.**
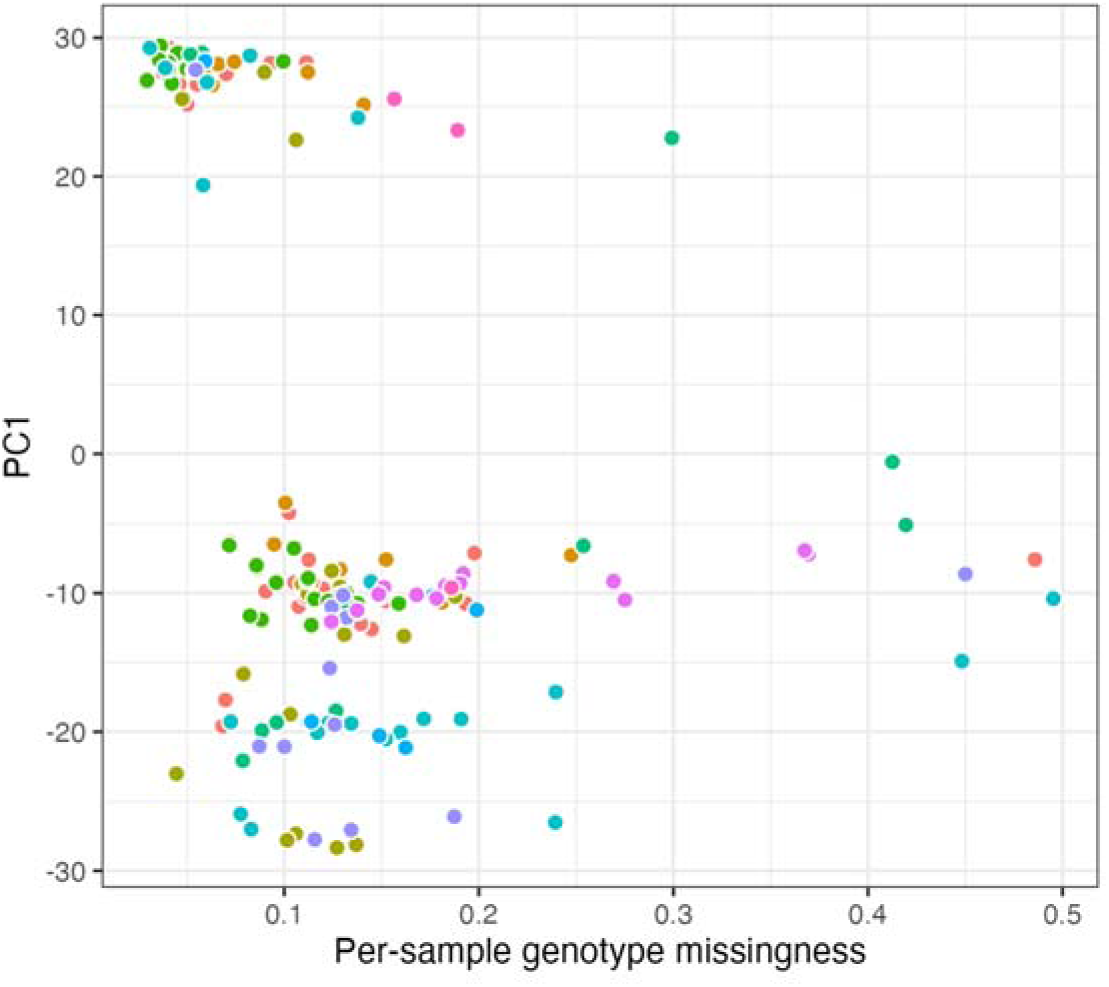
First principal component (PCA of 176 *Ips acuminatus* beetles, 4,278 unlinked SNPs) against per-individual genotype missingness, coloured by forest. The cluster at high PC1 and low missingness is clonal lineage C1, which explains the association of PC1 with missingness (Table S4).

**Figure S8.**
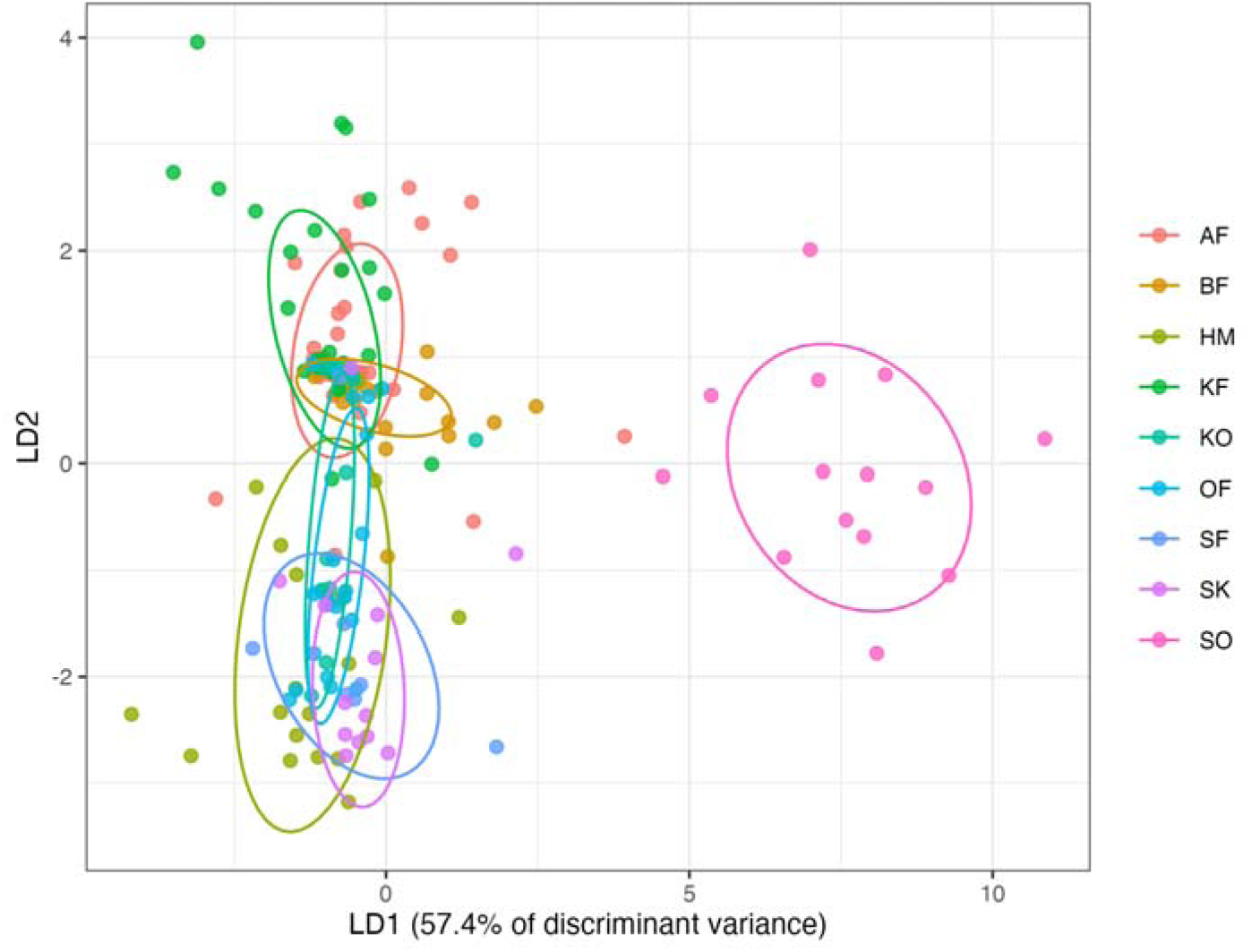
Discriminant analysis of principal components (DAPC) of all 176 *Ips acuminatus* beetles (clonal and sexual) with forests as prior groups (45 retained components; 34.3% correct assignment, 11.1% expected by chance). SO, the only forest without clones, separates along LD1. ZW is not shown because only three beetles were retained. Forest codes: AF, Augustów Forest; BF, Białowieża Forest; HM, Holy Cross Mountains; KF, Knyszyn Forest; KO, Koło Forest District; OF, Oder Forest; SF, Silesian Forest; SK, Skierniewice Forest District; SO, Sobibór Forest District.

**Figure S9.**
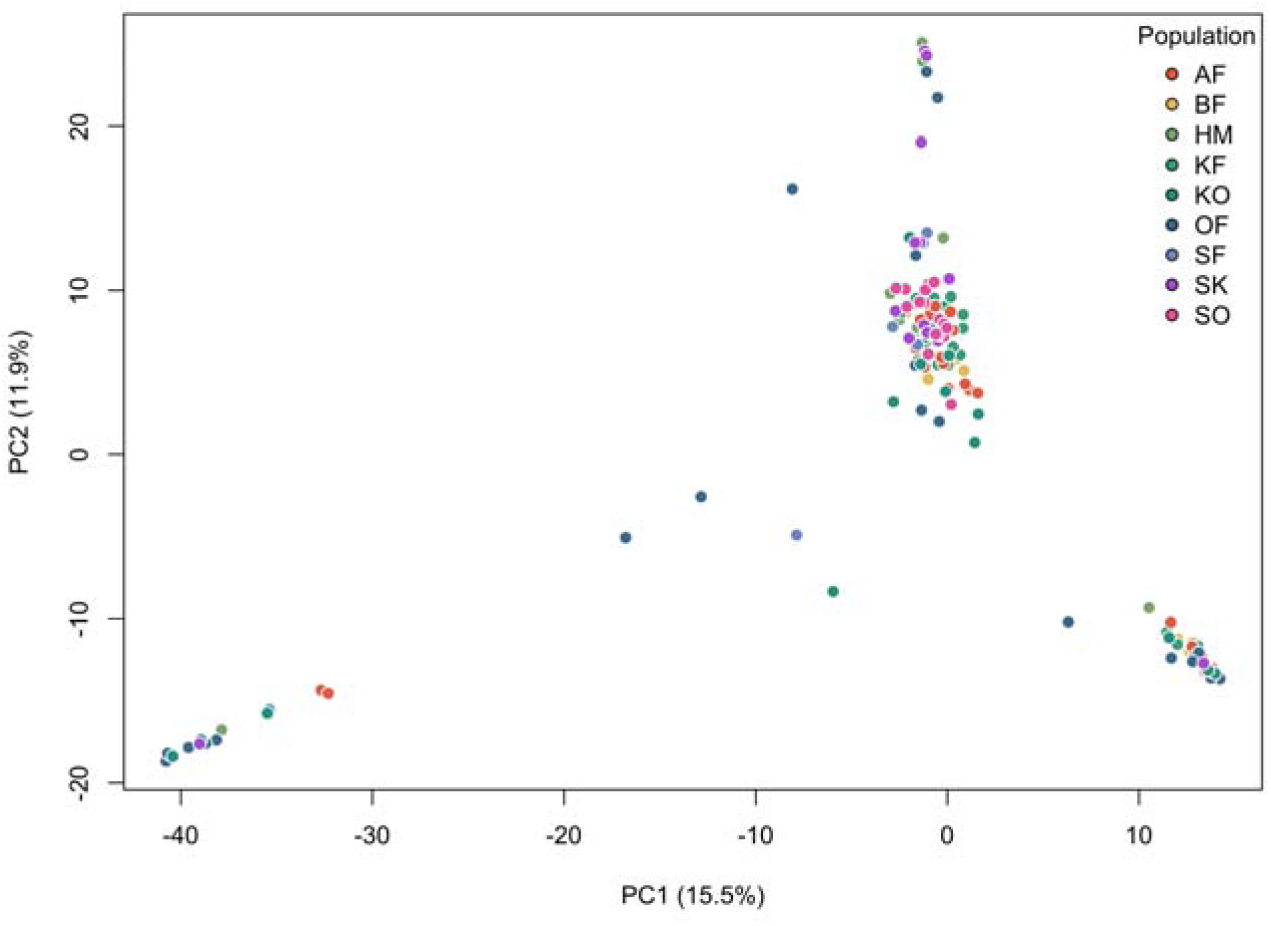
PCA of the de novo Stacks dataset (180 *Ips acuminatus* beetles, 1,157 SNPs; ZW and five low-yield libraries excluded), coloured by forest. Tight clusters containing beetles from several forests correspond to clonal lineages (Table S7). Forest codes: AF, Augustów Forest; BF, Białowieża Forest; HM, Holy Cross Mountains; KF, Knyszyn Forest; KO, Koło Forest District; OF, Oder Forest; SF, Silesian Forest; SK, Skierniewice Forest District; SO, Sobibór Forest District.

**Figure S10.**
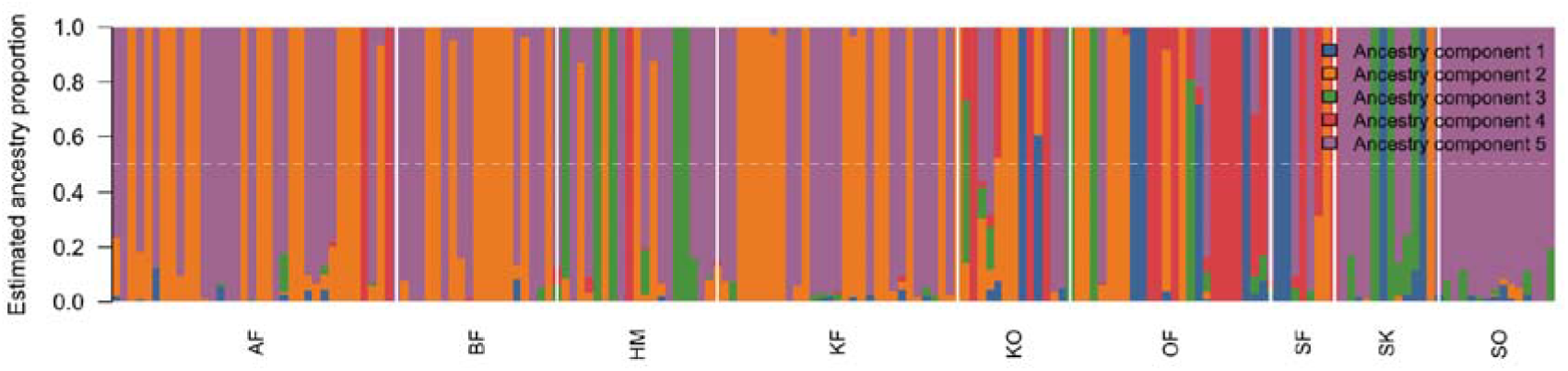
ADMIXTURE ancestry proportions for the de novo Stacks dataset (180 *Ips acuminatus* beetles) at K = 5 (lowest mean cross-validation error, 0.207), with beetles grouped by forest. Ancestry components 1, 2, 3 and 4 correspond to clonal lineages C4, C1, C3 and C2, respectively, and component 5 to sexual beetles and lineage C5 (Table S7). Forest codes: AF, Augustów Forest; BF, Białowieża Forest; HM, Holy Cross Mountains; KF, Knyszyn Forest; KO, Koło Forest District; OF, Oder Forest; SF, Silesian Forest; SK, Skierniewice Forest District; SO, Sobibór Forest District.

**Figure S11.**
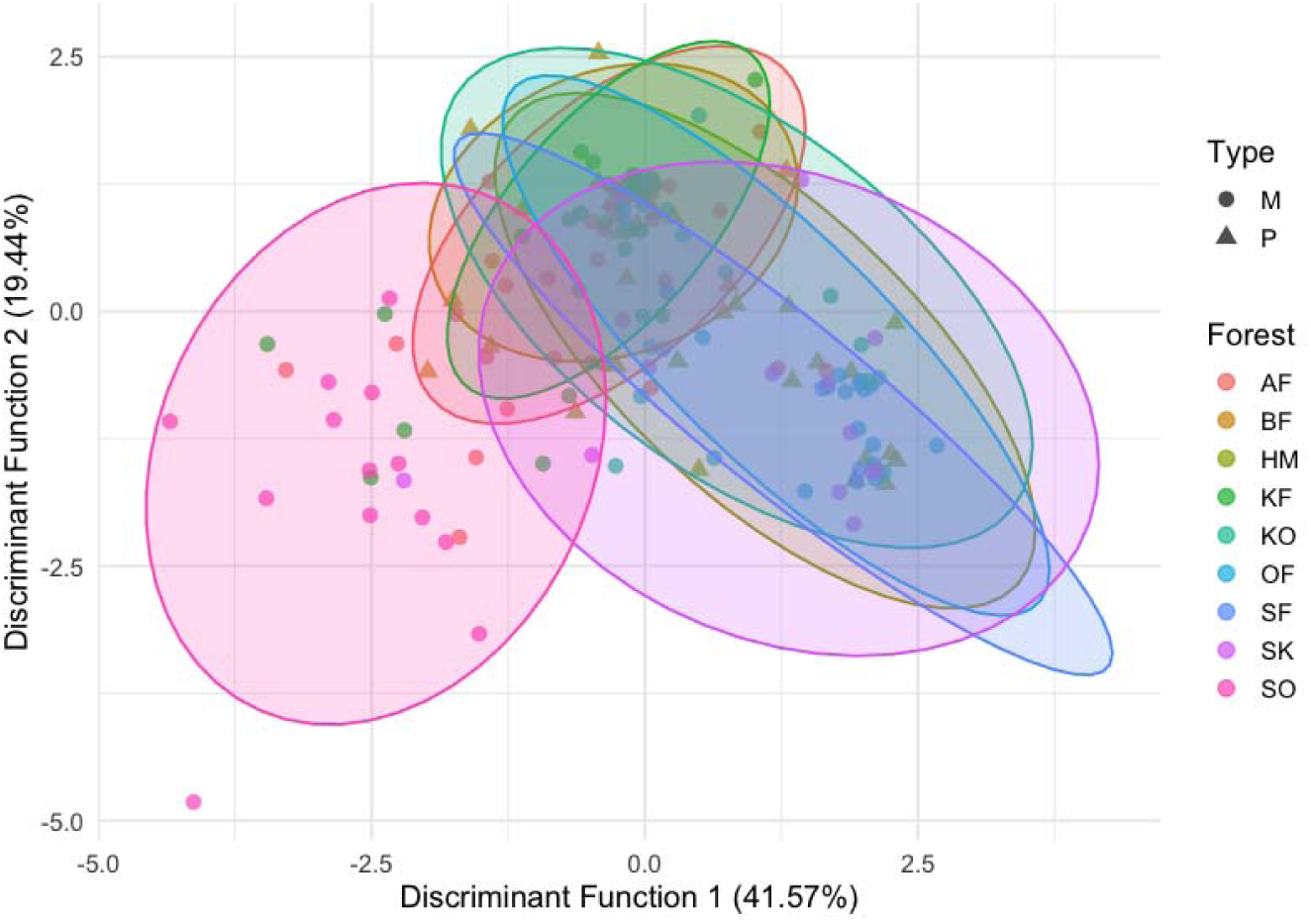
DAPC of the de novo Stacks dataset (180 *Ips acuminatus* beetles) with forests as prior groups and five retained principal components. Symbols show forest type (circles, M, managed; triangles, P, primeval). Forest codes: AF, Augustów Forest; BF, Białowieża Forest; HM, Holy Cross Mountains; KF, Knyszyn Forest; KO, Koło Forest District; OF, Oder Forest; SF, Silesian Forest; SK, Skierniewice Forest District; SO, Sobibór Forest District.

**Figure S12.**
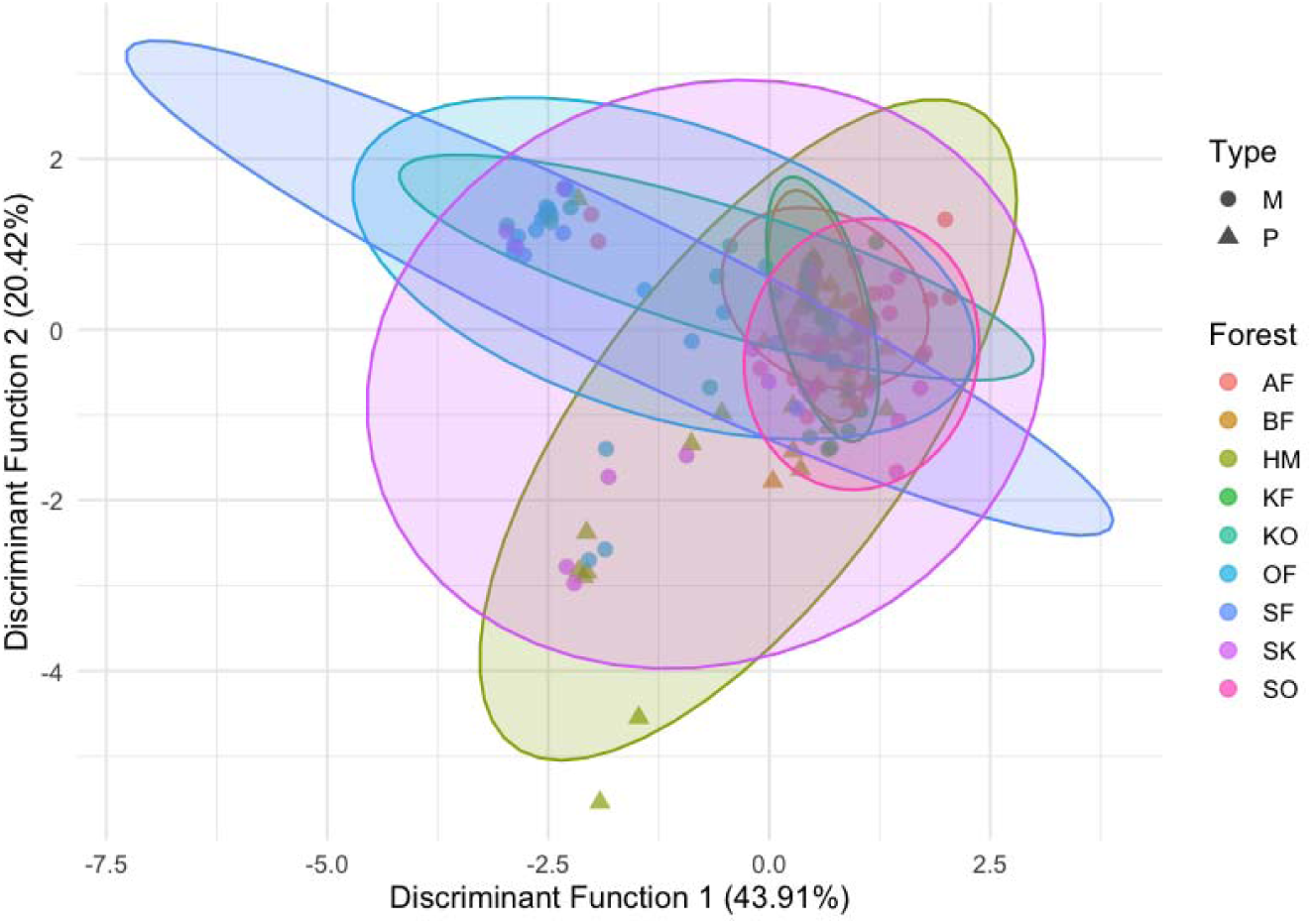
DAPC of the de novo Stacks dataset (180 *Ips acuminatus* beetles) with ten retained principal components; symbols as in Figure S11. Forest codes: AF, Augustów Forest; BF, Białowieża Forest; HM, Holy Cross Mountains; KF, Knyszyn Forest; KO, Koło Forest District; OF, Oder Forest; SF, Silesian Forest; SK, Skierniewice Forest District; SO, Sobibór Forest District.

**Figure S13.**
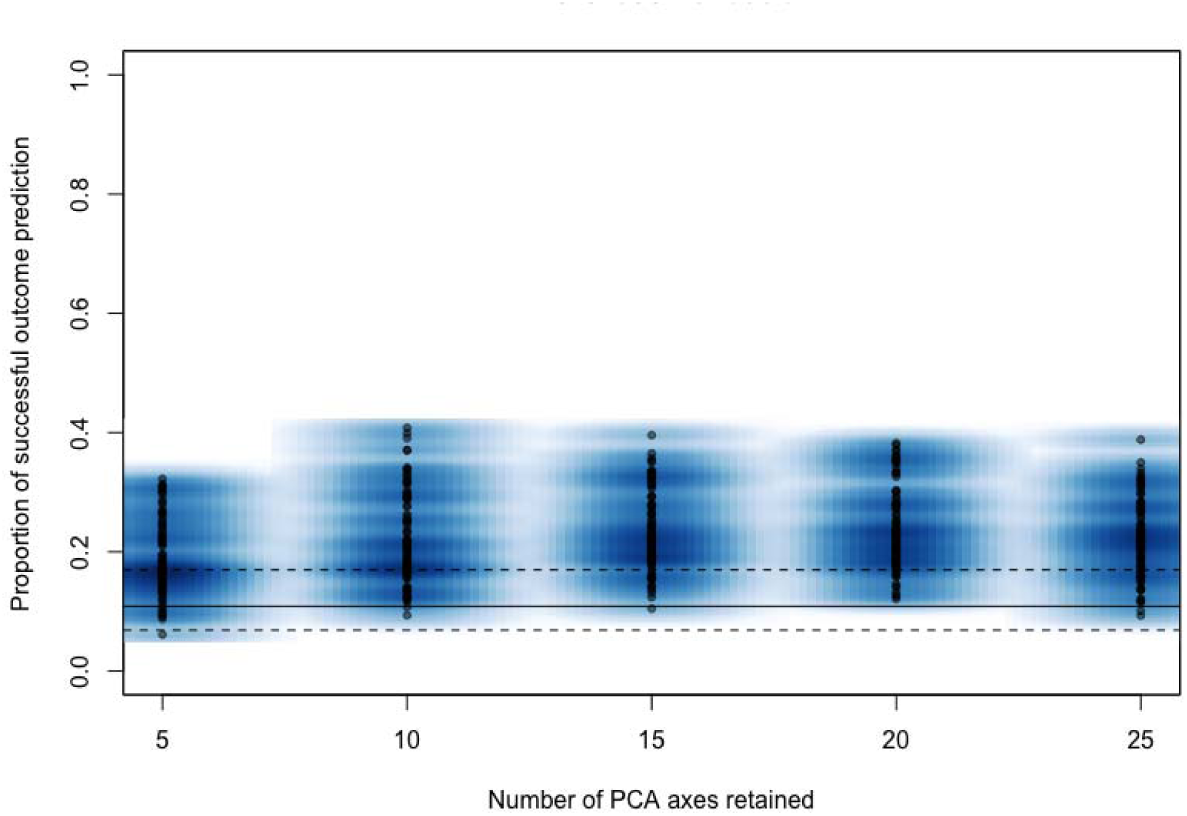
Cross-validation of DAPC for the de novo Stacks dataset (180 *Ips acuminatus* beetles): proportion of beetles assigned to the correct forest by number of retained principal components. Points are replicates; the solid and dashed lines show the mean and 95% interval expected under random assignment.

